# Native human kinetochore particles are discrete microtubule tip couplers

**DOI:** 10.64898/2026.12.10.773019

**Authors:** Anderson R Frank, Natalie A Heitkamp, Charles L Asbury, Sue Biggins

**Affiliations:** Howard Hughes Medical Institute, Division of Basic Sciences, Fred Hutchinson Cancer Center, Seattle, WA 98109, USA; Department of Neurobiology and Biophysics, University of Washington, Seattle, WA 98195, USA

## Abstract

Faithful chromosome segregation requires forces generated by dynamic microtubule tips to pull replicated chromosomes apart. Microtubules capture chromosomes through kinetochores, multiprotein complexes that assemble on centromeres. Although most kinetochore components are conserved, differences in centromere organization and the emergence of metazoan-specific components raise questions about which kinetochore mechanical behaviors are conserved. Whether metazoan kinetochores on regional centromeres are composed of discrete units capable of mechanical behaviors including microtubule tip-coupling remains unknown. Here we purify native human kinetochore particles spanning the CENP-A nucleosome, the constitutive centromere-associated network, and the KNL1-MIS12-NDC80 network. Using force spectroscopy, we show that single particles suffice for persistent tip-coupling under load and directionally asymmetric grip on the microtubule lattice. These results define a core kinetochore-microtubule coupling unit and support a model in which regional human kinetochores are composed of discrete functional units.

## INTRODUCTION

Accurate chromosome segregation is required for an organism’s growth and development. Segregation errors result in uneven whole-chromosome gains or losses, also known as aneuploidy, that can cause disease or lethality. Successful segregation requires mechanical forces generated by dynamic spindle microtubules to pull replicated chromosomes into daughter cells^1–4^. Central to this process is the kinetochore, a multiprotein complex that assembles at the centromere and binds spindle microtubules^5–7^. During cell division, kinetochores must maintain load-bearing attachments to growing and shortening microtubule tips in order to generate forces and drive chromosome segregation. While individually purified kinetochore subcomplexes (e.g., the NDC80 subcomplex, which is the main microtubule binding component of the kinetochore^8,9^) can form load-bearing attachments to microtubules *in vitro*^10–16^, robust tip-coupling at the single-particle level is unique to more complete kinetochore assemblies^17^. This difference suggests the architecture of a complete kinetochore gives rise to mechanical behaviors that support chromosome segregation, making it critical to understand the regulation and function of the kinetochore as an ensemble.

Previously, our group developed a method for the single-step affinity purification of native kinetochore particles from budding yeast^17,18^. Combining this purification approach with optical trapping-based force spectroscopy, we reconstituted important steps in the kinetochore-microtubule attachment cycle and discovered that individual yeast kinetochore particles are sophisticated protein machines^17,19^. *In vivo*, kinetochores initially capture the sides of spindle microtubules, forming so-called ‘lateral’ or ‘lattice’ attachments^20–22^, and subsequently establish ‘end-on’ attachments, which are essential for chromosome segregation^6,23^. By reconstituting lateral attachments *in vitro*, we found that kinetochores exhibit directionally asymmetric grip on the microtubule lattice, displaying a stronger association when pulled toward the microtubule plus end tip^19^. This directional grip probably promotes accuracy during early mitosis by stabilizing correct attachments even before kinetochores find microtubule ends^24^. After establishing end-on attachments, the kinetochores of correctly attached, bioriented chromosomes (i.e., bound to the tips of microtubules emanating from opposing sides of the cell) come under high tension as the pulling forces of disassembling microtubules are opposed by chromosome cohesion^6,23,25,26^. *In vitro*, we found that applying tension to individual kinetochore-microtubule attachments directly stabilizes their interaction^17^. The resulting catch bond-like behavior could selectively stabilize correctly bioriented attachments *in vivo*. Combined, studies of native yeast kinetochore particles have provided numerous insights into how eukaryotic chromosomes are segregated accurately and efficiently^17,19,27–33^.

Although individual kinetochore subunits are highly conserved, there are important differences between the budding yeast kinetochore and kinetochores in other eukaryotes. For example, budding yeast have a point-centromere arrangement where a single centromeric nucleosome seeds a kinetochore that attaches to a single microtubule^34,35^. The ability of individual budding yeast kinetochore particles to recapitulate complex mechanical behaviors *in vitro* is consistent with this point-centromere arrangement. By contrast, many other eukaryotes, including humans, have chromosomes with regional centromeres that attach approximately fifteen to twenty microtubules^36,37^. These differences have led to competing models about human kinetochore organization: specifically, whether the human kinetochore is composed of discrete units that are architecturally and functionally similar to the budding yeast kinetochore^38–40^, or whether the human kinetochore-microtubule interface functions like an unconstrained molecular lawn^41,42^. Furthermore, the human kinetochore is estimated to contain approximately twice as many unique components as the budding yeast kinetochore, including metazoan-specific components that could significantly alter the mechanical behaviors of human kinetochores^7,34,39,43,44^. Such differences in fundamental mechanical behaviors could have major implications for how erroneous kinetochore-microtubule attachments are detected and corrected, and for how kinetochores regulate cell cycle progression.

Extensive biochemical reconstitution, quantitative cellular imaging, and structural studies have been invaluable in elucidating important principles of human kinetochore assembly and the contribution of specific kinetochore components to microtubule tip-coupling^5,6,13,16,39,40,44–57^. However, the complexity of the human kinetochore, both in terms of the number of subunits and the post-translational modifications that regulate assembly and function^5–7^, has made it difficult to fully reconstitute functional human kinetochore-microtubule attachments. Here, we report the purification of native human kinetochore particles representing a core assembly spanning the CENP-A nucleosome, the constitutive centromere-associated network, and the KNL1-MIS12-NDC80 network. By applying force spectroscopy, we show that these single particles exhibit essential kinetochore behaviors *in vitro* including persistent tip-coupling under mechanical load and directionally asymmetric grip on the microtubule lattice. Our findings define a human kinetochore-microtubule coupling unit and support a model in which the human kinetochore is assembled from repetitive, discrete units that exhibit a conserved set of mechanical behaviors.

## RESULTS

### CENP-C purification isolates core kinetochore components

Immunopurification of the outer kinetochore protein Dsn1 – a member of the conserved Mis12 subcomplex – isolated the majority of budding yeast inner and outer kinetochore proteins^17^. Immunopurification using other subunits as handles failed to isolate similarly complete kinetochore assemblies. Successful isolation of the majority of kinetochore components by purification of a single component, Dsn1, indicated that the budding yeast kinetochore forms a discrete, and relatively stable unit *in vivo*. To enable the purification of native human kinetochore complexes, we examined the ability of different kinetochore components to serve as purification handles. We used CRISPR-Cas9 genome editing in HEK 293T/17 cells to introduce a 3xFLAG epitope tag at the endogenous loci of the inner kinetochore components CENP-A, CENP-C, CENP-U, and CENP-T, as well as the outer kinetochore components DSN1, KNL1, NUF2, SKA1, and SPAG5/Astrin (Figure S1A). We isolated clones with homozygous editing of the target gene and, to facilitate large-scale growth, adapted cells to suspension culture. Kinetochore assembly is cell cycle regulated and the association of inner and outer kinetochore subunits peaks during mitosis; thus, we treated cells overnight with the microtubule depolymerizing agent nocodazole to enrich for mitotic cells^43,58^. Cell lysates were prepared in a buffer previously described for the purification of native yeast kinetochore particles^17^, and tagged proteins were isolated by anti-FLAG immunoprecipitation. Analysis of 3xFLAG peptide eluates by SYPRO Ruby staining of sodium dodecyl sulfate-polyacrylamide gels (SDS-PAGE) revealed distinct protein interaction profiles across the panel of tagged kinetochore proteins (Figure 1A). Purification of several handles, including CENP-A, CENP-C, CENP-U, CENP-T, DSN1, KNL1, and NUF2 isolated many co-purifying proteins, while SKA1 and SPAG5/Astrin appeared to have fewer interacting partners. The latter purifications possibly reflect isolation primarily of the given subcomplex – the SKA subcomplex or Astrin-SKAP subcomplex, respectively (Figure 1A).

**Figure 1:**
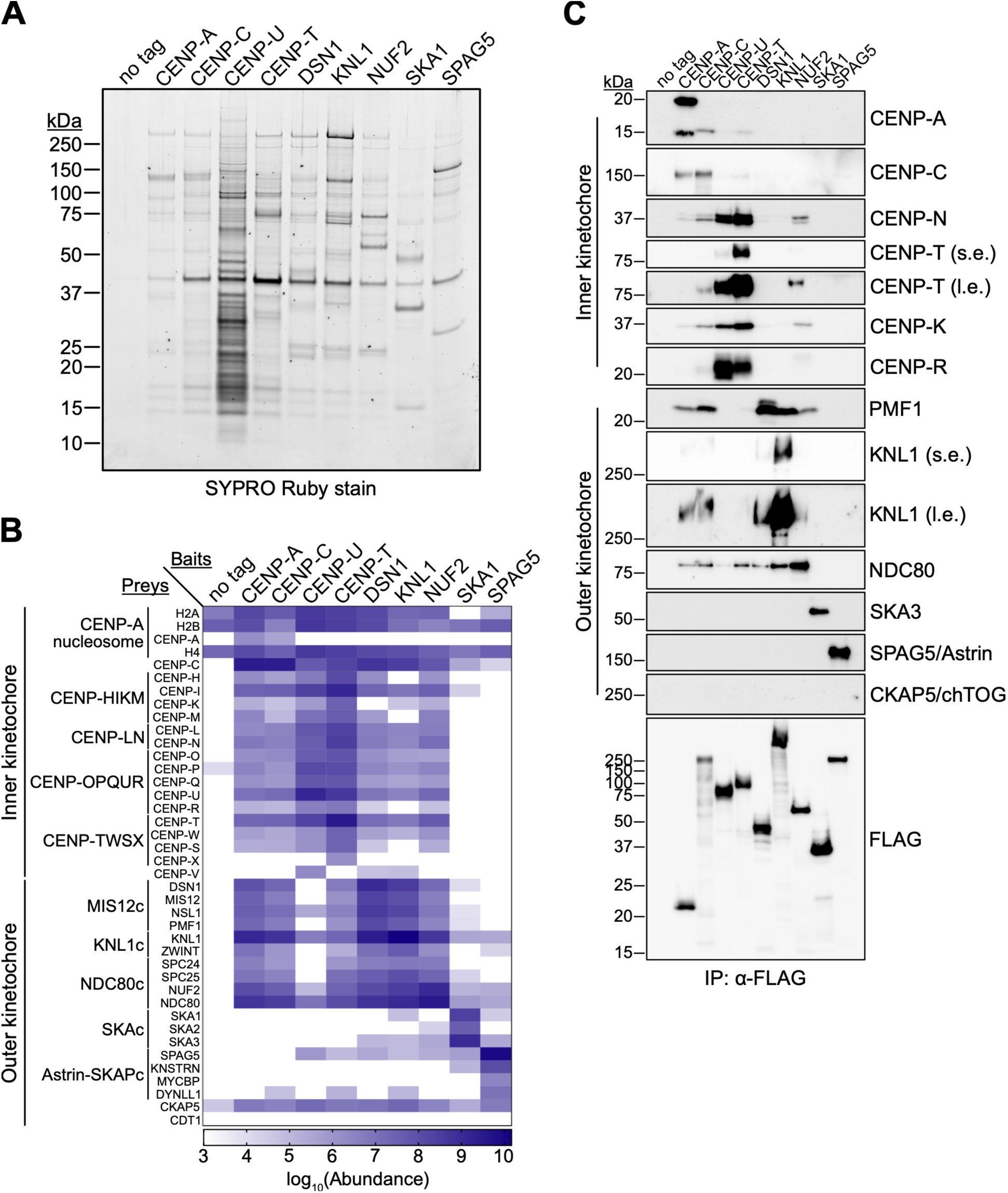
CENP-C purification isolates a core kinetochore complex. **A)** SYPRO Ruby-stained SDS-PAGE gel of anti-FLAG immunopurification (IP) for indicated proteins. **B)** Heat map of label-free quantification abundance values from anti-FLAG IP-mass spectrometry analysis. Proteins that were not detected were assigned an arbitrary value of 1E3. **C)** Immunoblots for co-purifying kinetochore proteins following anti-FLAG IP of indicated proteins. Blots were probed with antibodies against proteins indicated to the right of each blot. s.e. = short exposure; l.e. = long exposure. For all experiments, cells were treated with 300 nM nocodazole overnight to enrich for mitotic cells. Kinetochore proteins were endogenously tagged as follows: ^3xFLAG^CENP-A, ^3xFLAG^CENP-C, CENP-U^3xFLAG^, ^3xFLAG^CENP-T, DSN1^3xFLAG^, ^3xFLAG^KNL1, NUF2^3xFLAG^, ^3xFLAG^SKA1, ^3xFLAG^SPAG5.

Eluates from anti-FLAG purifications were further analyzed by liquid chromatography-tandem mass spectrometry (LC-MS/MS). We detected high confidence tryptic peptides corresponding to almost all core subunits of the inner kinetochore/constitutive centromere-associated network (CCAN) and to the outer kinetochore <u>K</u>NL1, <u>M</u>IS12, <u>N</u>DC80 (KMN) network in anti-FLAG purifications of CENP-A, CENP-C, CENP-T, DSN1, KNL1, and NUF2 (Figure 1B and Table S1). In addition to mediating microtubule attachment, the kinetochore is a scaffold and target for the spindle assembly checkpoint, a biochemical signaling cascade that delays anaphase onset until proper kinetochore-microtubule attachments are established^59–62^. Consistent with this role, core kinetochore proteins, as well as components of the spindle assembly checkpoint and fibrous corona – a protein network thought to aid in kinetochore capture of spindle microtubules – were among the most abundant proteins detected in these purifications (Figures 1B, S1B-C, and Table S1). The co-isolation of spindle checkpoint and fibrous corona components was likely enhanced by treating cells with nocodazole, which stimulates spindle checkpoint activation and fibrous corona assembly, prior to harvest^63–66^.

Through analysis of the mass spectrometry data, we found that some handles isolated more complete assemblies. For example, we primarily detected the SKA and Astrin-SKAP subcomplexes by LC-MS/MS after immunoprecipitation of SKA1 or SPAG5/Astrin but largely failed to detect other core kinetochore components (Figures 1B, S1B-C, and Table S1). This is consistent with the SDS-PAGE results suggesting these purifications isolated relatively few protein partners (Figure 1A). We observed that certain kinetochore proteins – CENP-U, CENP-T, DSN1, and KNL1 – primarily isolated kinetochore components representative of their respective position within the kinetochore (i.e., inner kinetochore proteins for CENP-U and CENP-T and KMN components for DSN1 and KNL1) (Figure 1B). Purification of CENP-U isolated the greatest number of protein partners, which potentially explains the more intense banding pattern observed by SDS-PAGE gel analysis; however, many of these were not kinetochore-related (Figures 1A, S1C, and Table S1). In contrast, purification of the inner kinetochore proteins CENP-A and CENP-C isolated both inner kinetochore and KMN components with a slight enrichment for KMN proteins (Figure 1B).

We identified similar patterns when we analyzed the purifications by immunoblot for members of each kinetochore subcomplex. Inner kinetochore proteins such as CENP-U and CENP-T isolated higher levels of other inner kinetochore subcomplexes including the CENP-HIKM, CENP-LN, CENP-OPQUR, and CENP-TWSX subcomplexes, with limited isolation of the outer kinetochore KMN subcomplexes (Figure 1C). Conversely, outer kinetochore proteins such as DSN1 and KNL1 primarily isolated members of the outer kinetochore KMN subcomplexes with limited inner kinetochore subcomplex purification (Figure 1C). CENP-C, and to a lesser extent, CENP-A, supported the purification of both inner and outer kinetochore components, including members of all the inner kinetochore and KMN subcomplexes (Figure 1C). However, we failed to detect other microtubule binding elements of the outer kinetochore in our purifications, such as CKAP5/chTOG, the SKA subcomplex, and the Astrin-SKAP subcomplex, which may be due to using nocodazole to synchronize cells in mitosis^67–69^ (Figure 1C). The combined mass spectrometry and immunoblotting analyses suggested that CENP-C purification isolated the most complete kinetochore assemblies, spanning from the centromeric nucleosome to the KMN network, so we pursued biophysical studies of CENP-C-purified kinetochore material.

### CENP-C-purified kinetochore particles form load-bearing attachments to dynamic microtubule tips

To enable functional testing of CENP-C-purified kinetochore complexes with dynamic microtubules, we established a new cell line with a tandem 3xFLAG-6xHis epitope tag. The 6xHis tag allows linkage to polystyrene microbeads that have been functionalized with an anti-His monoclonal antibody. Complexes linked to the microbeads can then be utilized in a series of optical trap-based assays to study the mechanical properties of purified kinetochores attached to microtubules^17,19,70^.

We performed anti-FLAG purifications from cell lines carrying untagged CENP-C, 3xFLAG-CENP-C, or 3xFLAG-6xHis-CENP-C, all subjected to overnight nocodazole treatment (Figure S2A). Undiluted eluates from each purification were incubated with anti-His microbeads and subsequently introduced into a microscope slide-based flow chamber with dynamic microtubules grown from seeds anchored to the coverslip surface. To assess microtubule binding capacity, beads were captured with a laser-based optical trap, positioned in the vicinity of microtubule plus ends, and then the trapping laser was shuttered to release beads from the trap (Figure 2A). If beads are decorated with functional kinetochores, then the beads should stably associate with microtubules following release from the laser trap. Consistent with this hypothesis, we found that beads prepared with material from 3xFLAG-6xHis-CENP-C purifications readily bound microtubules. Approximately 80% of beads bound microtubules when prepared with the undiluted elution, and bead binding decreased in a dilution-dependent manner (Figure 2B and Table S2). Conversely, beads prepared with material from 3xFLAG-CENP-C purifications that lacked the 6xHis tag, or with material from untagged purifications, exhibited minimal or no binding to microtubules, confirming that robust binding with the 3xFLAG-6xHis-CENP-C material was specific (Figure 2B and Table S2).

**Figure 2:**
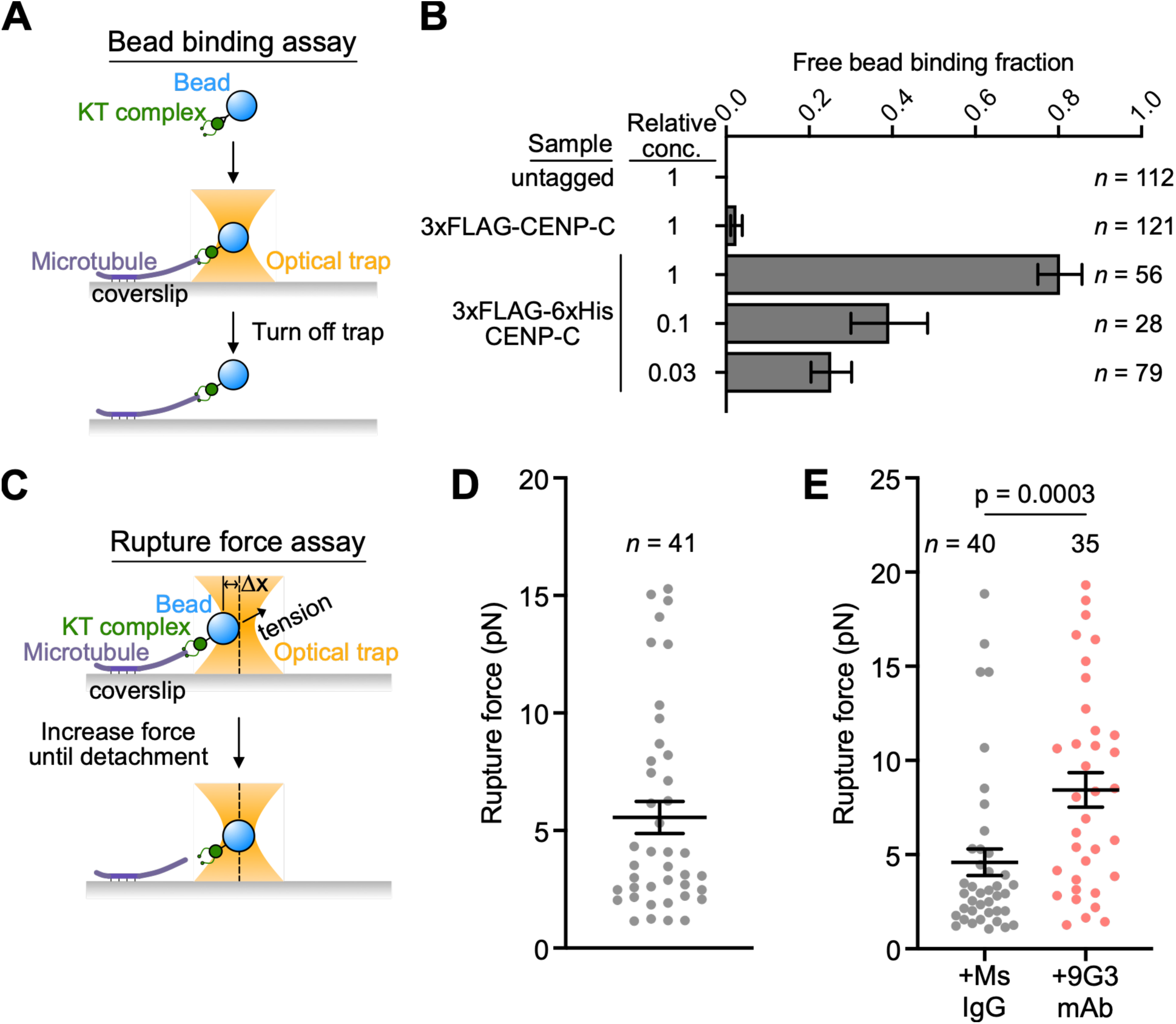
CENP-C-purified kinetochore complexes form load-bearing attachments to dynamic microtubule tips. **A)** Schematic depicting microtubule bead binding assay. Kinetochore complexes are bound to microbeads via His–anti-His linkage. **B)** Fraction of beads, *f*, that stably associated with microtubules. **C)** Schematic depicting rupture force assay. **D)** Rupture force distribution for undiluted 3xFLAG-6xHis-CENP-C-purified kinetochore complexes. Data was collected during the same experiment as bead binding fraction shown in B). **E)** Rupture force distribution for undiluted 3xFLAG-6xHis-CENP-C-purified kinetochore complexes pretreated with the indicated antibodies. For all experiments, *n* is the total number of events depicted or analyzed. Data in B) and F) are plotted as *f* ± (*f*(1-*f*)/*n*)^1/2^. Data in D) and G) are plotted as mean ± SEM. Data in D) and G) were collected with a trap stiffness of *k* = 0.107 and 0.165 pN/nm, respectively. Statistical significance in G) was assessed by Mann-Whitney test. KT = kinetochore; Relative conc. = relative concentration; IgG = immunoglobulin G; mAb = monoclonal antibody.

To measure microtubule attachment strengths, we prepared beads using an undiluted elution of 3xFLAG-6xHis-CENP-C kinetochore material, resulting in beads that were densely coated with the material. Beads were positioned at the plus end tips of dynamic microtubules and tension on the microtubule tip-attachment was progressively increased until the bead dissociated from the tip, resulting in a ‘rupture’ event (Figure 2C). Initial trials determined that CENP-C-purified material supported an average attachment strength of approximately 5.6 pN, which is ∼60% of the strength previously measured for wild-type budding yeast kinetochore particles purified via the Dsn1 or Cnn1 proteins (∼9 pN) (Figures 2D, S2B, and Table S2)^33^.

To confirm that the load-bearing attachments we observed were specifically dependent on outer kinetochore components, we sought to modulate the strength of purified material by targeting the main microtubule binding element of the kinetochore, the NDC80 subcomplex. We utilized an antibody-based approach wherein purified kinetochore material was pre-incubated with 9G3 – a monoclonal antibody that hyperstabilizes kinetochore-microtubule attachments when injected into cells and whose epitope has been mapped to amino acid residues 200-215 of the NDC80 protein^9^ – or a mouse IgG as a negative control. Antibody-incubated kinetochore material was mixed with anti-His beads and attachment strength was assessed as above (Figure S2C)^71^. Similar to the results observed following injection into cells, pre-incubation with 9G3 strengthened microtubule attachments, increasing the mean rupture force from 4.6 pN to 8.4 pN (Figures 2E, S2D, and Table S2). This increase in rupture strength was also accompanied by an increase in the fraction of force ramp trials that exceeded the trap’s maximum, from 12% with mouse IgG pre-treatment to 22% with 9G3 pretreatment, with many of these ‘escape’ events occurring at forces between 15 and 25 pN (Figure S2D and Table S2). Combined, these data demonstrate that the CENP-C-purified kinetochore material forms load-bearing microtubule tip-attachments through the primary outer kinetochore component, NDC80.

### Single human kinetochore particles support load-bearing attachments to microtubule tips

Previous work demonstrated that even a single budding yeast kinetochore particle can form a persistent, load-bearing attachment to a dynamic microtubule tip^17^, which is consistent with the point-centromere configuration of the budding yeast chromosome. Humans, however, have regional centromeres that attach multiple microtubules and contain hundreds of copies of individual kinetochore components^5–7,39^. These differences have led to competing models for the organization of the human regional kinetochore: i) a discrete unit model, where regional kinetochores are composed of repetitive microtubule-attaching units similar to the budding yeast kinetochore^38–40^ and ii) a molecular lawn model, where regional kinetochores are composed of a disorganized network of microtubule binders that display cooperative behavior^41,42^. These models yield different predictions for the *in vitro* behavior of purified human kinetochore material. The molecular lawn model predicts that *in vitro* microtubule-coupling behavior should vary strictly with the surface-density of purified material on a substrate. Below a certain threshold density, coupling by a disorganized lawn should fail. Conversely, if the human kinetochore is composed of discrete functional units, then single kinetochore-like particles exhibiting all-or-nothing microtubule-coupling behavior might exist. To distinguish between these two models, we tested whether native human kinetochore particles function as discrete, single couplers.

We prepared CENP-C-purified kinetochore material and assessed bead binding and attachment strength following 10- to 30-fold dilution of the material. If the native human kinetochore material functions at the single-particle level, then we would predict: i) that the fraction of beads capable of binding microtubules should vary predictably with the decoration density on the beads and ii) that kinetochore-microtubule attachment strength should remain constant as decoration density is reduced below the single-particle limit^17,72,73^. Purified material displayed a monotonic decrease in bead binding following dilution (Figures 3A, S3A, and Table S3). The fraction of microtubule-binding beads, *f*, plotted as a function of the relative concentration of the purified material, *C*, was fit using two Poisson probability functions: *f(C) =* 1 – e^-λ*C*^, or *f(C) =* 1 – e^-λ*C*^ – λ*C*•e^-λ*C*^, representing the probability that one or more particles, or two or more particles, respectively, are sufficient for binding^17,74^. Across three biological replicates, the observed binding fractions were uniformly better fit by a model where one or more particles are required for binding (Figures 3A, S3A, and Table S3).

**Figure 3:**
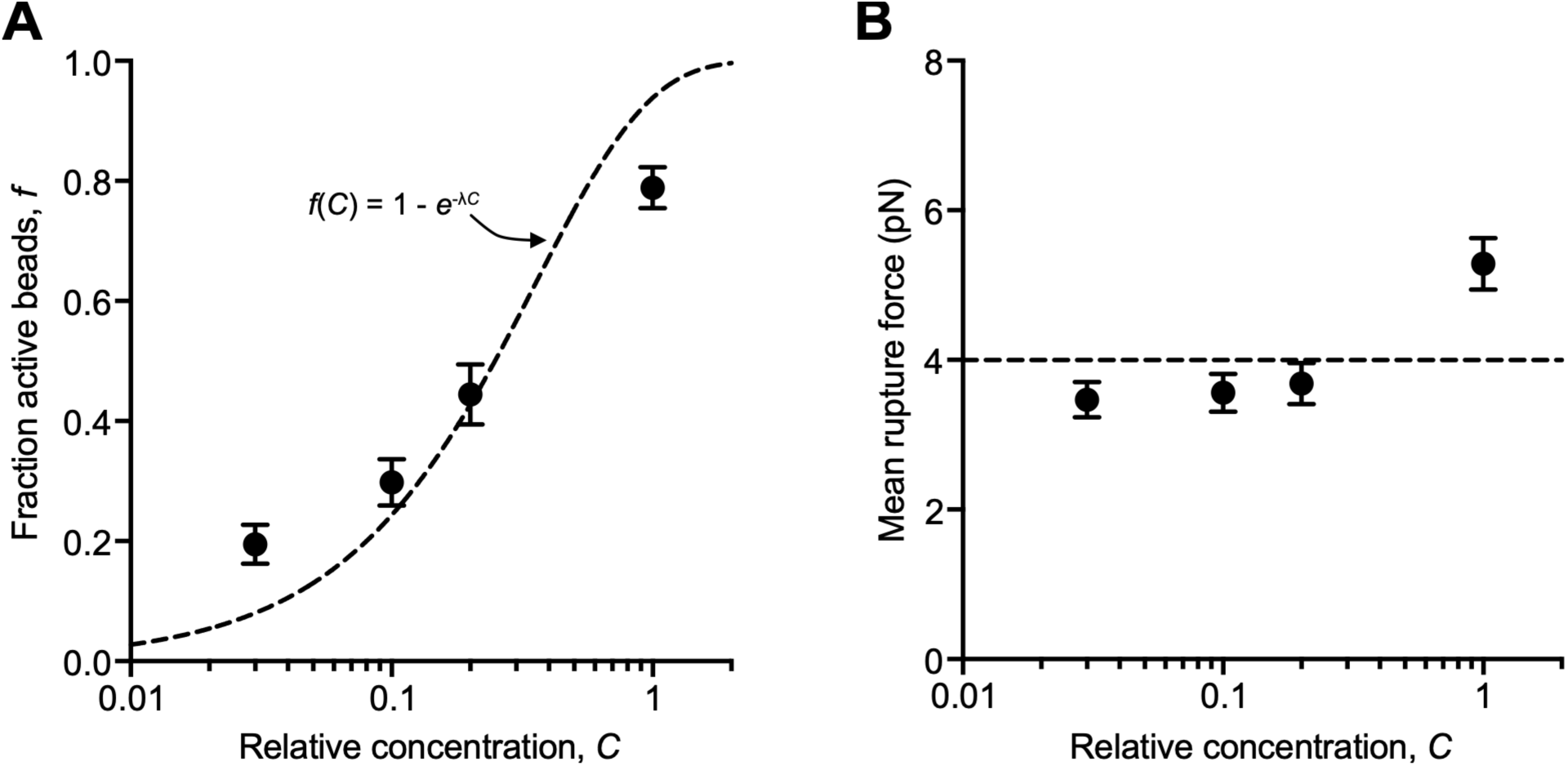
Single human kinetochore particles support load-bearing attachments to microtubule tips. **A)** Fraction of beads that bound microtubule tips, *f*, versus relative concentration, *C*. Data are plotted as *f* ± (*f*(1-*f*)/*n*)^1/2^ and the dashed line is the curve fit of *f(C) =* 1 – e^-λ*C*^. Data are from *n* = 142, 99, 141, and 149 beads for *C* = 1, 0.2, 0.1, and 0.03, respectively. **B)** Mean rupture force versus relative concentration. Data are plotted as mean ± SEM and the dashed line is the average of the four points. Data are from *n* = 115, 80, 98, and 85 rupture events for *C* = 1, 0.2, 0.1, and 0.03, respectively. Data for A-B) represent combined results from three independent batches of CENP-C-purified kinetochore particles.

In the same experiments, we used the rupture force assay (Figure 2C) to assess attachment strengths at each dilution. The fraction of attachments that survived the ∼1 pN preload force, applied prior to initiating the force ramp, remained constant across dilutions (Figure S3B and Table S3). Beads prepared with undiluted material displayed a mean rupture strength of 5.3 pN (Figures 3B, S3C-F, and Table S3). Beads prepared with material diluted 5-fold displayed a modest, yet statistically significant decrease in strength, with a mean of 3.6 pN (Figures 3B, S3C-F, and Table S3). Thereafter, mean rupture strengths remained constant, with continued dilution by as much as 30-fold (Figures 3B, S3C-F, and Table S3). The observation that binding activity became rarer upon dilution while the rupture strength remained largely unchanged indicates that the CENP-C-purified material remains functional at the single-particle level. Combined with the observation that densely coated beads displayed higher rupture forces, these data suggest that human regional kinetochores are composed of discrete units capable of functioning both at the individual level, and also cooperatively, when multiple units can simultaneously attach and transmit load to a single microtubule tip.

### CENP-C purified kinetochore particles grip the microtubule lattice with directionally asymmetric strength

Initially, kinetochores capture the sides of microtubules and must then find microtubule plus end tips to establish end-on attachments, which are required for chromosome segregation^20–22^. Previous work from our group demonstrated that purified budding yeast kinetochores grip the microtubule lattice with directionally asymmetric strength, having a stronger association when pulled toward the microtubule plus end^19^. Recombinant human and yeast NDC80 subcomplexes exhibit a similar directionally asymmetric grip^19,75^; however, the degree of asymmetry is more pronounced for purified yeast kinetochores than for recombinant NDC80 subcomplexes^19^. This observation suggests that the architecture of native kinetochores, additional microtubule binding elements (e.g., the Dam1 subcomplex), or possibly both, contribute to directional asymmetry.

To investigate whether directional asymmetry extends to single human kinetochore particles, we used a previously described lattice-drag assay wherein purified particles were diluted below the single-particle limit (∼20% of beads were active), then bound to anti-His polystyrene beads, and positioned on the microtubule lattice with the laser trap^19^. The stage was subsequently moved parallel to the microtubule to apply a pulling force of ∼1 pN in the direction of either the microtubule plus or minus end, and bead velocity along the lattice was measured (Figures 4A-B, S4A, and Table S4). Plus and minus end-directed drags were repeated multiple times for eight unique bead-microtubule pairs (Figure S4A and Table S4).

**Figure 4:**
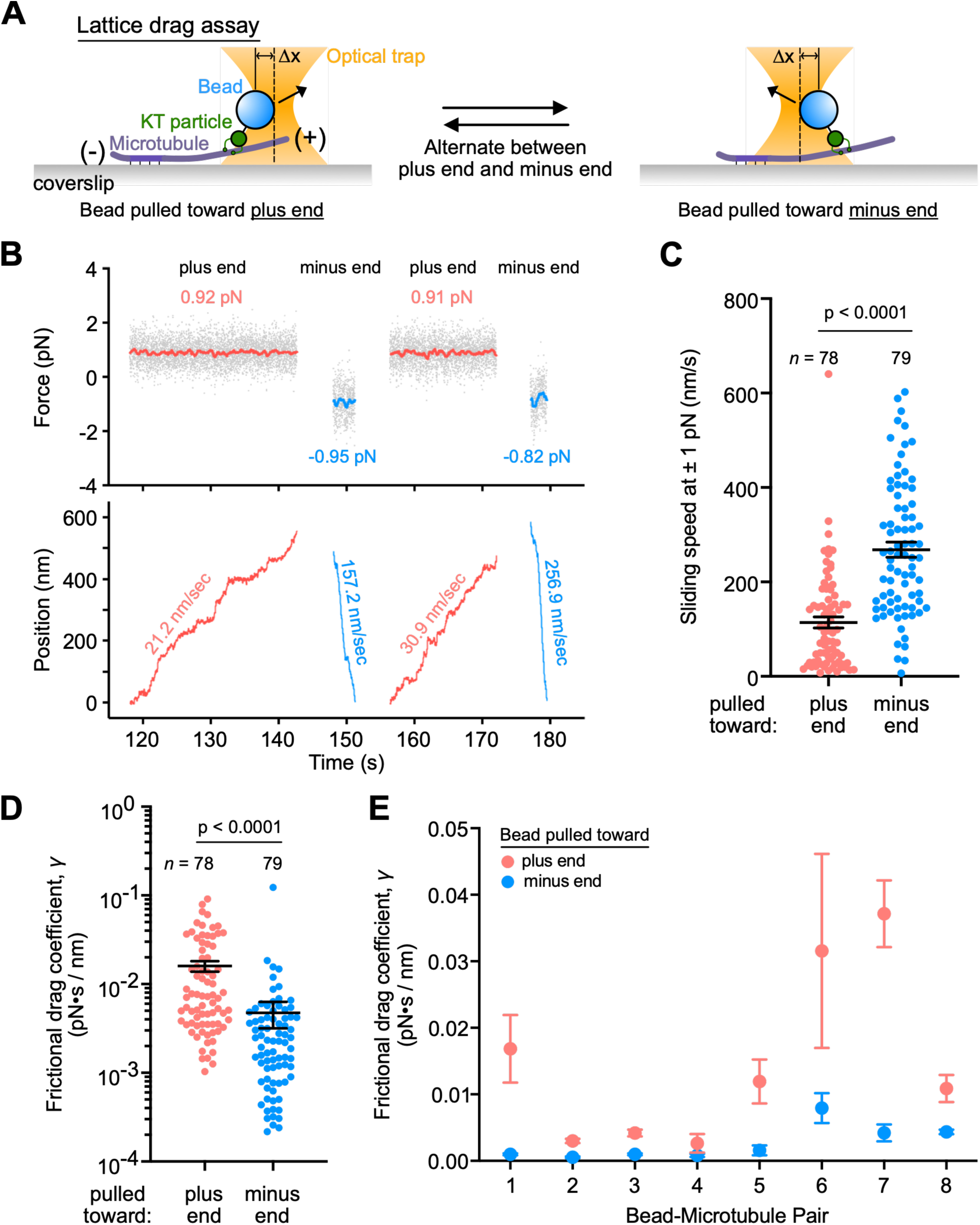
CENP-C purified kinetochore particles grip the microtubule lattice with directionally asymmetric strength. **A)** Schematic of the lattice drag assay. Bidirectional sliding toward microtubule plus and minus ends was performed by applying an ∼1 pN force. **B)** Record of force and position versus time for a kinetochore-decorated bead. **C)** Distribution of sliding speeds, *v*, for kinetochore-decorated beads. **D)** Distribution of frictional drag coefficients, *γ*, for kinetochore-decorated beads, which were derived by dividing applied force by sliding speed (*γ* = *F/v*). **E)** Frictional drag coefficients for each bead-microtubule pair. Data in C-E) are plotted as mean ± SEM. Data in E) are derived from *n* = 3-24 sliding events in each direction. Statistical significance in C-D) were assessed by Kolmogorov-Smirnov test. KT = kinetochore.

CENP-C-purified native human kinetochore particles exhibited a directionally asymmetric grip along the microtubule lattice, with sliding speeds for beads pulled toward the plus end of the microtubule approximately 2.4-fold lower, on average, than for beads pulled toward the minus end (114 ± 12 nm/sec versus 268 ± 16 nm/sec, respectively) (Figures 4B-C and Table S4). Consistent with the observed differences in sliding speed, the frictional drag coefficient (derived by dividing applied force by average sliding speed) was approximately 3.4-fold higher for beads pulled toward the microtubule plus end (Figure 4D and Table S4). This is similar to differences in frictional drag previously measured for recombinant human NDC80 subcomplexes, but approximately 1.5-fold less than for budding yeast kinetochore particles (Figure S4B)^19^, suggesting that the primary determinant of asymmetric grip for native human kinetochore particles is the NDC80 subcomplex. Asymmetry in the frictional drag coefficient was observed across all eight bead-microtubule pairs, resulting in ratios (defined as plus end frictional drag coefficient divided by minus end frictional drag coefficient) ranging from 2.5 to 21 (Figures 4E, S4C, and Table S4). Combined, these data demonstrate that individual native human kinetochore particles exhibit directionally asymmetric grip on the microtubule lattice, a mechanical behavior also found in native budding yeast kinetochores and recombinant yeast and human NDC80 subcomplexes.

### Single human kinetochore particles track continuously with dynamic microtubule tips

During chromosome segregation *in vivo*, kinetochores must track the growth and shortening of dynamic microtubule tips while under tension. To determine whether single native human kinetochore particles are capable of this tip-coupling behavior, we utilized a previously described force clamp assay^11,17^. Polystyrene microbeads were sparsely decorated with CENP-C-purified kinetochore particles and subsequently attached to the plus ends of dynamic microtubules grown from coverslip-anchored seeds. Tension was applied to the kinetochore-microtubule attachment by movement of the computer-controlled specimen stage, and constant tension on the kinetochore-microtubule linkage was achieved by feedback control (Figure 5A).

**Figure 5:**
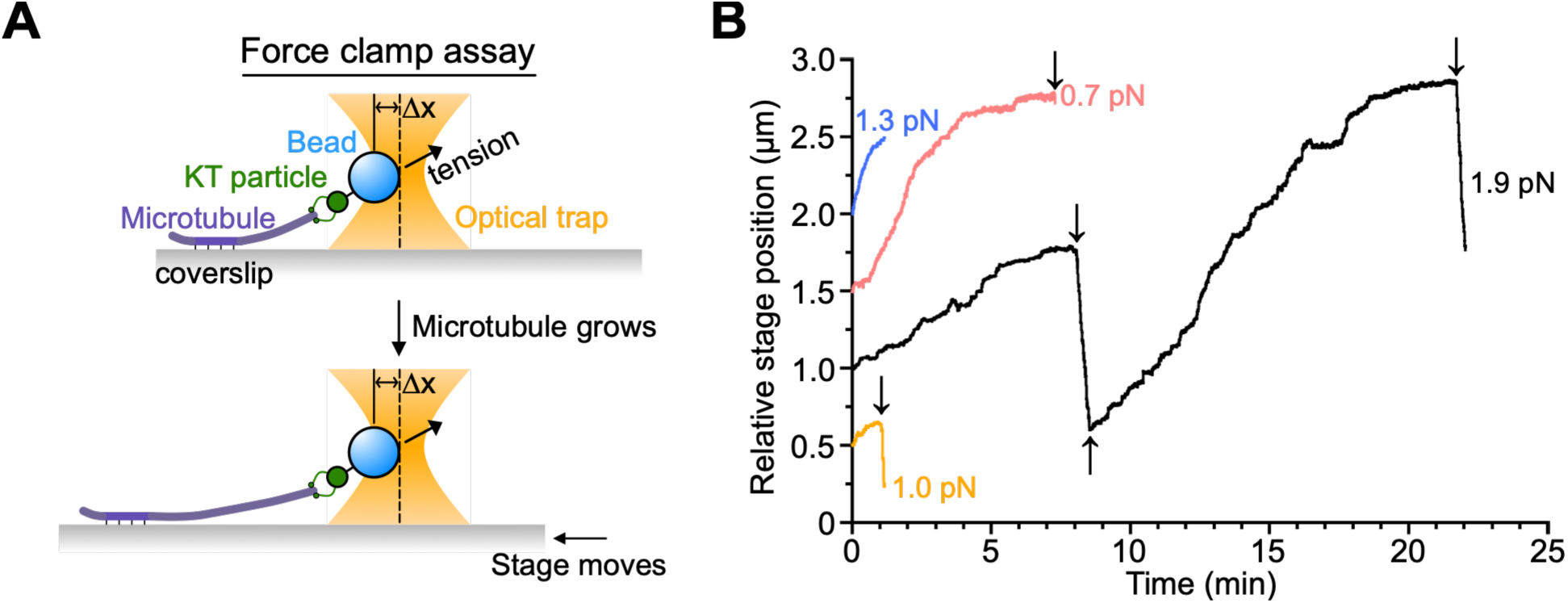
Single human kinetochore particles track continuously with dynamic microtubule tips. **A)** Schematic depicting the optical trap force clamp assay. Constant tensile load was maintained on kinetochore-microtubule attachments by feedback control of the specimen stage. **B)** Records of stage position versus time for tip-attached microbeads under the indicated tensile load. Arrows mark transitions between microtubule growth and shortening.

We monitored the behavior of tip-attached particles under forces ranging from 1 to 2 pN (Figures 5B, S5A-C, and Table S5). The particles supported persistent tip-coupling, with attachments lasting on average 3.2 ± 1.4 min (range: 0.1 to 22.0 min) (Figures 5B, S5A-E, and Table S5). Of these coupling events, 11/16 (69%) ended with detachment during microtubule growth while 5/16 (31%) ended with detachment during shortening (Figure S5A and Table S5). While we primarily observed particles that tracked microtubule growth and then detached (10/16; 63%), we observed multiple particles (6/16; 37%) that maintained tip-attachments during the spontaneous switches between microtubule growth and shortening, in some cases tracking through multiple transitions (Figures 5B, S5B, and Table S5).

During periods of microtubule assembly, the particles tracked with growing microtubule tips for 419 ± 111 nm, on average (Figures S5A, S5D, and Table S5). Microtubule shortening events were relatively brief (9.9 ± 4.0 s versus 149.6 ± 38.5 s for growth events); however, the particles tracked with disassembling tips for 346 ± 153 nm, on average, moving toward the microtubule seed and performing work against the tension applied by the laser trap (Figures S5A, S5E, and Table S5). These data demonstrate that single CENP-C-purified human kinetochore particles can persistently track dynamic microtubules while under mechanical load – the most fundamental behavior of kinetochores *in vivo*.

## DISCUSSION

Kinetochores are molecular machines that must establish stable, yet dynamic linkages in order to couple the genome to microtubules during cell division. How the many individual components of a kinetochore give rise to its fundamental behaviors remains an open question. Despite evolutionary conservation of most subunits, differences in centromere organization and kinetochore composition have raised the question of which aspects of kinetochore architecture and behavior are conserved from budding yeast to humans. Here, we purified native human kinetochore particles and used single-molecule force spectroscopy to probe their mechanical properties. Our findings demonstrate that core mechanical functions are conserved between budding yeast and humans. Moreover, the observation that native human kinetochore particles exhibit these behaviors at the single-particle level suggests that human regional kinetochores are composed of discrete functional units (Figure 6).

**Figure 6:**
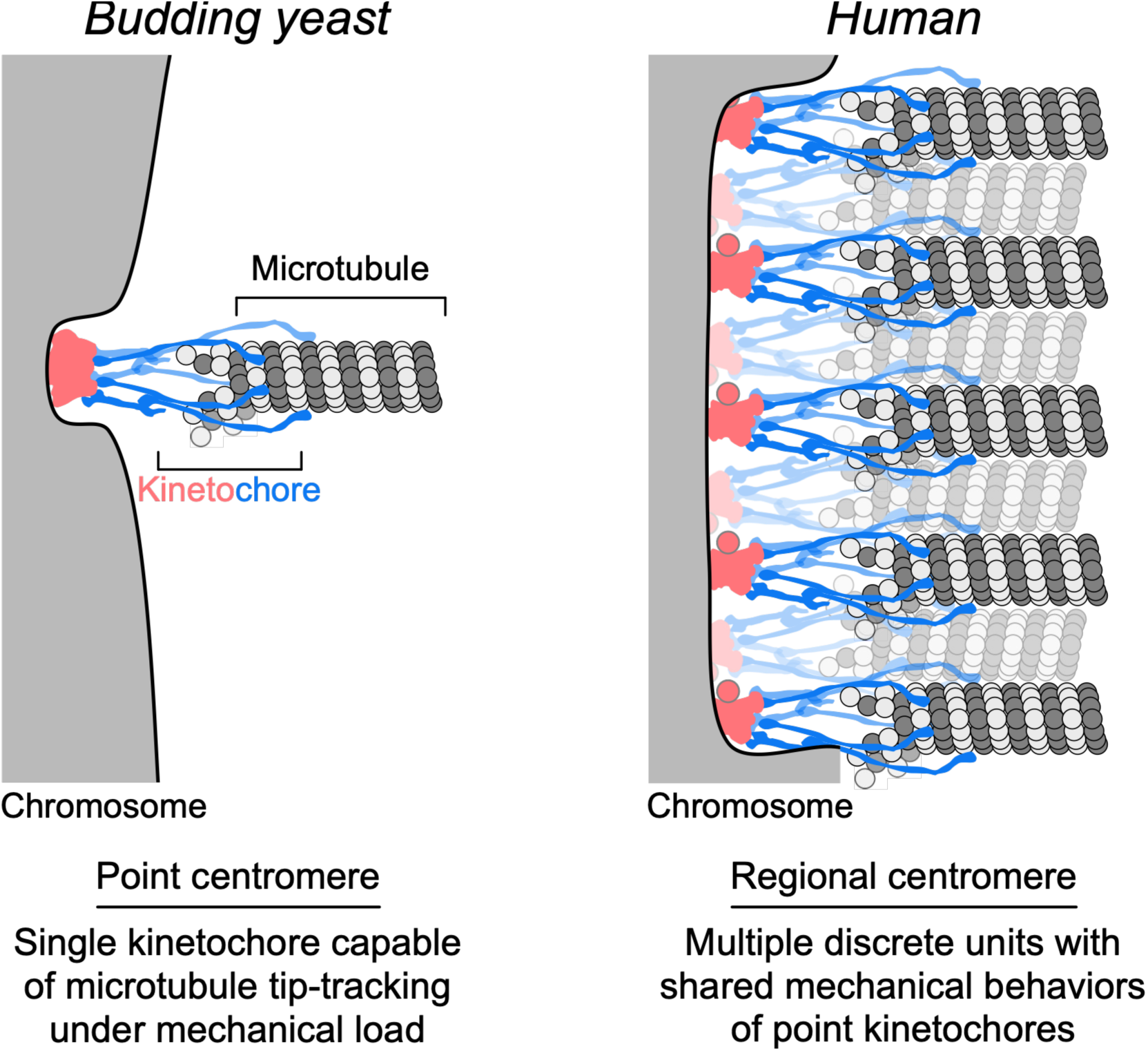
**Model of human regional kinetochore organization in discrete microtubule tip-coupling units.**

Leveraging CRISPR-Cas9 genome editing, we established a panel of cell lines where we endogenously tagged human kinetochore components and systematically tested which component(s) isolate human kinetochore particles. A subset of kinetochore proteins – CENP-A and CENP-C – supported the isolation of more comprehensive particles. We therefore wondered, what makes these proteins unique? In its role as a ‘blueprint’ of the kinetochore, CENP-C contacts and organizes many inner kinetochore subcomplexes, while also binding directly to the outer kinetochore MIS12 subcomplex^40,47,49,76,77^. Similarly, CENP-A binds multiple inner kinetochore components, including CENP-C^40,78,79^. These extensive contacts might explain why these handles isolate more complete assemblies. While kinetochore assemblies isolated through other handles are less complete, these could serve as valuable tools for comparative analyses to determine which specific components are required for particular functional behaviors exhibited by the more complete particles.

Based on proteomic analyses, we propose that the CENP-C-purified particles described here represent a core kinetochore assembly where several accessory microtubule binding elements from the outer kinetochore including CKAP5/chTOG, the SKA subcomplex, and the Astrin-SKAP subcomplex are largely absent. The core particles displayed asymmetric grip on the microtubule lattice and persistent microtubule tip-tracking while under load, suggesting that a minimal unit composed of the CENP-A nucleosome, CCAN, and KMN network is sufficient for these behaviors. This sufficiency contrasts with budding yeast kinetochore particles, where accessory microtubule binding elements such as the Dam1 complex are required for stable end-on attachments and tip-coupling under load^17,80^. While accessory elements are not strictly required for tip-coupling by human kinetochore particles *in vitro*, they are undoubtedly essential for accurate chromosome segregation *in vivo*, and they are likely to contribute significantly to microtubule tip attachment strength and other sophisticated mechanical behaviors^6,13,29,57,68,69,81–83^. Consistent with this idea, Stu2 – the yeast homolog of CKAP5/chTOG – and the Dam1 complex – a proposed functional homolog of the SKA subcomplex – strengthen tip-attachments and are required for the catch bond-like behavior of budding yeast kinetochores^17,29^. Considering that rupture strength might reflect the magnitude of force required to overcome friction at NDC80-microtubule interfaces^12,75^, it seems likely that accessory microtubule binding elements might enhance the directional asymmetry of lattice attachments by both budding yeast and human kinetochores. Whether human kinetochore-microtubule attachments exhibit catch bond-like stabilization under tension and, if so, which kinetochore components might be required for this behavior, remain open questions which require more complete kinetochore assemblies to address.

Previous work showed that the hyperstabilization of kinetochore-microtubule attachments induced by 9G3 microinjection *in vivo* is partly due to inhibition of Aurora B-mediated phosphorylation of NDC80, but it was also suggested that the antibody might modulate the NDC80-microtubule interaction more directly^9^. Our recapitulation of 9G3-dependent stabilization of kinetochore-microtubule attachments in an *in vitro* system without Aurora B confirms that the antibody can act directly. Modulating attachment strength by specifically targeting the NDC80 subcomplex with 9G3 also confirmed that the behavior we observed in laser trap assays is specifically dependent on NDC80. While the native human kinetochore particles individually form robust tip-attachments, microbeads densely coated with the particles exhibit stronger attachments, indicating a capacity for cooperative binding to microtubules. 9G3 treatment potentially enhances this cooperativity through antibody-mediated clustering of NDC80 complexes within a single kinetochore particle or across multiple kinetochore particles. Considering the prior work showing that oligomerization of NDC80 strengthens attachments and improves microtubule tip-tracking behavior^12,16^, and that induced oligomerization of CENP-T *in vivo* seeds formation of kinetochore-like assemblies that track microtubule tips *in vitro*^84^, we propose that clustering of kinetochore particles could be a general, physiological mechanism for modulating kinetochore-microtubule attachment strengths.

Persistent tip-coupling by discrete units within human regional kinetochores likely has important implications for spindle checkpoint signaling and its control of cell cycle progression. Relatively stable kinetochore-microtubule attachments might facilitate checkpoint silencing at the unit level, by allowing time to complete the cascade of necessary silencing events^59^. Conversely, in a fluid-like lawn of unconstrained microtubule binders that bind and unbind rapidly, less time would be available for checkpoint silencing at the individual binder level, potentially risking persistent checkpoint signaling or necessitating unrealistically high kinetochore-microtubule occupancy to silence the checkpoint^41,85^. In our view, the observations that spindle checkpoint signaling is localized to specific sites of perturbed kinetochore-microtubule attachment^86^, and that checkpoint silencing occurs at low kinetochore-microtubule occupancy^37,85^ seem most consistent with a model where attachment status is monitored at discrete units. How engagement of a few microtubules promotes regional checkpoint silencing requires additional investigation^37,85^, but it is plausible that the cooperative binding of multiple discrete units to a single microtubule could satisfy the attachment requirements for silencing the spindle checkpoint. We anticipate that further delineation of human kinetochore behaviors will provide insight into how mechanical force, error correction mechanisms, and spindle checkpoint signaling combine to promote accurate chromosome segregation.

## MATERIALS AND METHODS

### Cell culture

HEK 293T/17 cells (female) were purchased from the American Type Culture Collection (ATCC CRL-11268). For adherent culture, cells were grown in a humidified incubator at 37 °C and 5% CO_2_ and cultured in complete DMEM (defined as high-glucose DMEM (Thermo Fisher 11995073) supplemented with 10% FBS (Thermo Fisher A5670701) and 2 mM L-glutamine (Fisher 25-030-081)). For suspension culture, cells were first adapted to growth in Freestyle 293 Expression Medium (Thermo Fisher 12-338-026) by progressive dilution of complete DMEM. Briefly, cells cultured in 100% complete DMEM were serially passaged into the following ratios of complete DMEM:Freestyle Medium: 75:25, 50:50, 25:75, and 10:90. This adaptation was performed in a humidified incubator at 37 °C and 8% CO_2_ over approximately 7-10 days. After culture in 10:90 complete DMEM:Freestyle Medium, cells were trypsinized, washed one time with 100% Freestyle Medium, and seeded into vented shaker flasks (Celltreat) at ∼1-2E6 cells/mL in 100% Freestyle Medium, shaking at 125 rpm in a humidified incubator at 37 °C and 8% CO_2_. Suspension cells were passaged to maintain the cell concentration between approximately 0.4-3E6 cells/mL. Cells were cultured in suspension for at least three (3) passages (approximately 7-10 days) before being used for experiments. Cell lines were periodically tested for mycoplasma contamination using a PCR-based assay (abm G238).

### CRISPR-Cas9 genome editing

We used the Integrated DNA Technologies (IDT) CRISPR HDR Design Tool to identify crRNA sequences and homology-directed repair (HDR) templates for introducing epitope tags at the endogenous loci of CENP-A, CENP-C, CENP-U, CENP-T, DSN1, KNL1, NUF2, SKA1, and SPAG5/Astrin. We tried to minimize potential disruptions to protein structure and protein-protein interactions by avoiding termini with well-defined structural elements (e.g., histone-fold domains) or that are known to be important for protein-protein interactions. Where possible, we used a combination of literature resources and large-scale CRISPR-Cas9 tagging efforts^87^ to determine which terminus tolerates epitope tagging. IDT CRISPR HDR Design Tool-generated Alt-R^TM^ crRNAs were purchased from IDT. HDR templates were purchased as gBlocks or Alt-R^TM^ HDR donor oligos (only for CENP-A editing) from IDT. gBlocks were amplified by PCR and purified via PCR cleanup kit (Qiagen) before elution in a minimal volume of nuclease-free water. Respective gene targeting sgRNAs were prepared by combining equal volumes of 100 μM crRNA and 100 μM ATTO550 tracrRNA (IDT 1075928), heating the mixture at 95 °C for 5 min on a dry heat block, and then slowly cooling to room temperature. RNP complexes were prepared by combining the assembled sgRNA with Alt-R^TM^ S.p. Cas9 Nuclease V3 (IDT 1081058) at a ratio of 65 pmol sgRNA (1.2 μL of 50 μM sgRNA) and 50 pmol of Cas9 (0.8 μL of 62 μM Cas9) in a 5 μL reaction volume supplemented with Dulbecco’s Modified PBS (Thermo Fisher 14-190-250) and incubating at 37 °C for 30 min. Cells were transfected with gene-targeting RNP complexes and HDR repair templates using the SF Cell Line 4D-Nucleofector® X Kit (Lonza V4XC-2032) as follows: cells were collected by trypsinization, centrifuged for 5 min at 300*g*, resuspended in fresh media, and counted by trypan blue exclusion using a Countess II Cell Counter (Thermo Fisher). Approximately 2E5 cells/nucleofection were pelleted by centrifugation at 90*g* for 10 min and the media was gently removed. Cells were gently resuspended with 20 μL Buffer SF + Supplement/2E5 cells, aliquoted into tubes, mixed with the respective CRISPR-Cas9 RNP and HDR template (5 μL of RNP + 5 μL of HDR template at ∼200-500 ng/μL), and loaded into nucleofector strip cassettes. Cells were electroporated using a 4D-Nucleofector® X Unit (Lonza AAF-1003B and AAF-1003X) following program CM-130. Following nucleofection, cells were transferred to 96-well plates containing prewarmed recovery medium (complete DMEM supplemented with 1 μM AZD7648 and 3 μM ART558) and incubated at 37 °C overnight. The following day, cells were passed to a 12-well plate in complete DMEM without AZD7648 and ART558. Approximately 3-4 days post-nucleofection, cells were plated at low density in 15 cm dishes and individual subclones were isolated and expanded. Clones were screened by PCR-based genotyping and multiple clones with evidence of homozygous targeting were expanded.

### Cell treatment, harvest, and cryo-milling

For immunoprecipitation-mass spectrometry and immunoprecipitation-immunoblotting experiments with the full panel of tagged kinetochore protein cell lines, cells were expanded to 250 mL suspension cultures in 1 L flasks (Celltreat 229833) and grown to a density of ∼2-3E6 cells/mL. Cells were treated for approximately 18 hours with 300 nM nocodazole (MedChemExpress HY-13520) and pelleted by centrifugation at 1,000*g* for 10 min at 4 °C. Cells were resuspended with 50 mL ice cold 1X phosphate buffered saline (PBS) and pelleted by centrifugation at 1,000*g* for 10 min at 4 °C; this was repeated for a total of two wash steps. After the second wash, cells were resuspended with 10 mL ice cold 1X PBS and loaded into a 10 mL syringe (Fisher 14-823-16E) fitted with a cap (Amazon B08W9TZNMW) and placed inside a 50 mL conical tube before pelleting by centrifugation at 1,000*g* for 10 min at 4 °C. After pelleting in the capped syringe, the PBS was gently aspirated, the syringe cap was removed, and cells were dripped into a 50 mL conical tube filled with liquid nitrogen. Excess liquid nitrogen was decanted and the frozen cell ‘BBs’ were stored at -80 °C^88^. Cell BBs were pulverized by cryogenic milling using a Freezer/Mill (SPEX 6875) operating at 10 Hz with a 2 min ‘ON’, 2 min ‘OFF’ duty cycle; 10 cycles were performed. The resulting cell powder was stored at -80 °C. To purify concentrated material for laser trap experiments, a similar protocol was followed except cells were initially expanded to 1-3 L of cells grown as 500 mL cultures in 2 L flasks (Celltreat 229850) before nocodazole treatment. Cells were harvested as above and the resulting cell pellets (typically 15-20 mL of packed cells) were washed with ∼500 mL ice cold 1X PBS and loaded into 1 syringe/500 mL of original culture volume (i.e., 4 syringes/2 L of initial culture) for the final pelleting step before dripping into conical tubes filled with liquid nitrogen. Frozen cell BBs were then pooled before cryo-milling.

### Immunoprecipitation

Lysates for immunoprecipitation experiments were prepared by resuspending frozen cell powder with a 2:1 ratio of lysis buffer:cell powder (i.e, 2 mL lysis buffer per 1 g of cell powder). Cell powders were weighed out into tubes on liquid nitrogen. The tubes were uncapped and placed on ice for 1-2 min before the addition of lysis buffer. The buffer (Buffer H 0.15) composition is 25 mM HEPES-KOH, pH 8.0; 150 mM KCl; 2 mM MgCl_2_; 0.1 mM EDTA-KOH, pH 8.0; 0.5 mM EGTA-KOH, pH 8.0; 15% glycerol (v/v); and 0.1% NP-40; the final buffer was filtered with a 0.2 μm filter ^17^. Buffer H 0.15 was freshly supplemented with protease inhibitors (0.2 μM phenylmethylsulfonyl fluoride (PMSF); 20 μg/mL leupeptin; 20 μg/mL pepstatin; and 20 μg/mL chymostatin), phosphatase inhibitors (1 mM sodium pyrophosphate; 2 mM sodium-beta-glycerophosphate; 0.1 mM sodium orthovanadate; 5 mM sodium fluoride; and 0.2 μM microcystin-LR), and Benzonase (purified in-house and used at approximately 0.4-0.5 U/μL based on comparison to activity of commercially available Benzonase with a defined activity in U/μL). Samples were quickly resuspended in lysis buffer and allowed to incubate at 4 °C with end-over-end rotation for approximately 20-30 min before centrifugation at 21,100*g* for 10 min at 4 °C. Clarified lysate was carefully removed post-centrifugation and transferred to new tubes for immunoprecipitation experiments. Clarified lysates typically had a concentration of 12-15 mg/mL as determined by BCA (Thermo Fisher 23225).

Lysates prepared as above were used immediately for immunoprecipitations. For anti-FLAG immunoprecipitations, clarified lysates were incubated with 60 μL anti-FLAG beads/1 g of initial cell powder mass for 30 min at 4 °C with end-over-end rotation. Beads were subsequently washed three times with 15-20 bead volumes of Buffer H 0.15 supplemented with 2 mM DTT, protease inhibitors (0.2 μM phenylmethylsulfonyl fluoride (PMSF); 10 μg/mL leupeptin; 10 μg/mL pepstatin; and 10 μg/mL chymostatin), and phosphatase inhibitors (1 mM sodium pyrophosphate;

2 mM sodium-beta-glycerophosphate; 0.1 mM sodium orthovanadate; 5 mM sodium fluoride; and 0.1 μM microcystin-LR), followed by two washes with 15-20 bead volumes of Buffer H 0.15 supplemented with protease inhibitors (0.2 μM phenylmethylsulfonyl fluoride (PMSF); 10 μg/mL leupeptin; 10 μg/mL pepstatin; and 10 μg/mL chymostatin). Native elution was performed by resuspending beads in 1-1.67 mg/mL 3xFLAG peptide prepared in Buffer H 0.15 supplemented with protease inhibitors (0.2 μM phenylmethylsulfonyl fluoride (PMSF); 10 μg/mL leupeptin; 10 μg/mL pepstatin; and 10 μg/mL chymostatin) and incubating with gentle agitation for 30-40 min at room temperature.

Anti-FLAG beads were prepared as follows: up to 1mL of Protein G Dynabeads slurry (Thermo Fisher 100.09D) was thoroughly resuspended and washed twice with 1 mL of 0.1 M sodium phosphate buffer. Washed beads were resuspended with anti-FLAG antibody (GenScript custom order) in 0.1 M sodium phosphate buffer at 0.25 μg antibody/1 μL initial bead volume and incubated with gentle agitation for 30-40 min at room temperature. Beads were magnetized, excess antibody solution was removed, and beads were subsequently washed twice with 1 mL of 0.1 M sodium phosphate buffer + 0.02% Tween-20 and twice with 1 mL of 0.2 M triethanolamine, pH 8.0. Beads were then resuspended with 1 mL of 20 mM dimethyl pimelimidate (DMP; Sigma D8388) in 0.2 M triethanolamine, pH 8.0, and incubated with end-over-end rotation for 30 min at room temperature. Beads were magnetized, DMP solution was removed, and beads were resuspended with 1 mL of 50 mM Tris-HCl, pH 7.5, and incubated with end-over-end rotation for 15 min at room temperature. Beads were magnetized, Tris-HCl was removed, and beads were washed three times with 1 mL of PBS + 0.1% Tween-20 before resuspension in a volume of PBS + 0.1% Tween-20 equivalent to the starting volume of beads (i.e., an initial 1 mL of Protein G Dynabeads slurry was resuspended in 1 mL of PBS + 0.1% Tween-20). Beads were stored at 4 °C until use and used within two weeks of preparation.

### Immunoprecipitation and mass spectrometry

The protocol for immunoprecipitation described above was followed and approximately 2 g of cell powder was used for each sample. After the final wash step, samples were eluted in 1/3 of initial bead volume (i.e., 40 μL elution volume for 120 μL anti-FLAG beads) with 1 mg/mL 3xFLAG peptide prepared in Buffer H 0.15 supplemented with protease inhibitors. Eluates were combined with an appropriate volume of 4X NuPAGE LDS sample buffer (Thermo Fisher NP0007) and β-mercaptoethanol (Sigma M6250) was added to a final concentration of 10% (v/v). Samples were heated at 95 °C for 3 min then slowly cooled to room temperature. Samples were mixed thoroughly and approximately 10 μL was run on a 4-12% NuPAGE Bis-Tris gel in 1X MES-SDS running buffer at a constant 120 V before staining with SYPRO Ruby. The remaining sample was run into a 4-12% NuPAGE Bis-Tris gel in 1X MES-SDS running buffer for approximately 5 min at a constant 120 V and stained overnight with Coomassie G-250. The following day, the gel was destained, washed thoroughly with deionized water, and gel plugs above the 3xFLAG peptide band were excised and sectioned to ∼1-3 x 1-3 mm pieces using clean razor blades. The gel pieces were then subjected to trypsin digestion^89^.

LC-MS/MS analysis was performed by an Orbitrap Ascend Tribrid mass spectrometer (Thermo Scientific) operated in positive ion mode with a FAIMS interface. The Vanquish Neo UHPLC system (Thermo Scientific) LC system consisted of a fused-silica nanospray needle (PicoTip™ emitter, 50 μm ID x 20 cm, New Objective) packed in-house to 27 cm with ReproSil-Pur 120 C18-AQ (Dr. Maisch) and a trap (PepMap Neo C18 5μm, 0.3 mm ID x 5 mm, Thermo Scientific) with mobile phases of 0.1% formic acid (FA) in water (A) and 0.1% FA in 80% MeCN (B). The peptide sample was diluted in 20 μL of 0.1% FA, 2% MeCN and 18 μL was loaded onto the column and separated over a total run time of 115 minutes at a flow rate of 300 nL/min with a gradient from 2 to 8% B for 3 min, 8 to 30% B for 87 min, 30 to 45% B for 10 min, 45 to 60% B for 3 min, 60 to 99% B for 2 min, hold 99% B for 11 min. FAIMS MS/MS analysis occurred over a 1 second cycle time consisting of 1 full scan MS from 375-1500 m/z at resolution 240,000 followed by data dependent MS/MS scans cycling through FAIMS CV of -40, -60 and -80 using HCD activation with 27% normalized collision energy of the most abundant ions. Selected ions were dynamically excluded for 60 seconds after a repeat count of 1.

The MS/MS results were searched using Proteome Discoverer v3.1 against a human Universal Protein Resource (UniProt) sequence database downloaded on 11/1/2023 containing common contaminants with tryptic enzyme constraint set for up to two missed cleavages, oxidized methionine and phosphorylation of serine, threonine and tyrosine set as a variable modification, and carbamidomethylated cysteine set as a static modification. Peptide MH+ mass tolerances were set at 10 ppm. The results were filtered to include high-confident (peptide FDR < 1%) identifications.

### Immunoprecipitation and immunoblotting

The protocol for immunoprecipitation described above was followed and approximately 1.5 g of cell powder was used for each sample with 90 μL of anti-FLAG beads. After the final wash step, samples were eluted with 60 μL of 1 mg/mL 3xFLAG peptide prepared in Buffer H 0.15 supplemented with protease inhibitors. Eluates were combined with an appropriate volume of 4X NuPAGE LDS sample buffer and β-mercaptoethanol (Sigma M6250) was added to a final concentration of 10% (v/v). Samples were heated at 95 °C for 3 min then slowly cooled to room temperature. Samples were mixed thoroughly and approximately 10 μL was run on either 10% or 12% SDS-PAGE gels in 1X Tris-Glycine buffer at a constant 120 V. Proteins were transferred to 0.45 μm nitrocellulose membranes (BioRad 1620115) in a standard Towbin buffer for 2.5 hours at a constant 60 V at 4°C. After transfer, membranes were incubated with 5% (w/v) non-fat dry milk in PBS + 0.1% Tween-20 for 1 hour at room temperature with gentle rocking, washed thoroughly with PBS + 0.1% Tween-20, and incubated overnight with primary antibodies prepared in PBS + 0.1% Tween-20 + 0.01% sodium azide at 4 °C with gentle rocking. The following day, membranes were washed thoroughly with PBS + 0.1% Tween-20, incubated with secondary antibodies prepared in 5% (w/v) non-fat dry milk in PBS + 0.1% Tween-20 for 1 hour at room temperature with gentle rocking, washed thoroughly with PBS + 0.1% Tween-20, and then exposed to SuperSignal West Dura developing reagent (Thermo Fisher 34076). Images were collected using a ChemiDoc MP Imaging System (BioRad) using the standard chemiluminescence settings.

The following primary antibodies were used: rabbit anti-CENP-A (Cell Signaling Technology #2186; 1:1,000 dilution); guinea pig anti-CENP-C (MBL #PD030; 1:1,000 dilution); rabbit anti-CENP-N (Proteintech 16751-1-AP; 1:1,000 dilution); rat anti-CENP-T (MBL # D286-3; 1:1,000 dilution); rabbit anti-CENP-K (Proteintech 26208-1-AP; 1:1,000 dilution); rabbit anti-CENP-R (Proteintech 10743-1-AP; 1:1,000 dilution); rabbit anti-PMF1/NNF1 (abcam ab199531; 1:1,000 dilution); rabbit anti-KNL1/CASC5 (Cell Signaling Technology #26687; 1:1,000 dilution); mouse anti-NDC80/Hec1 (Santa Cruz sc-515550; 1:2,000 dilution); rabbit anti-SKA3 (GeneTex GTX80639; 1:500 dilution); rabbit anti-SPAG5/Astrin (Cell Signaling #60940; 1:1,000 dilution); rabbit anti-CKAP5/chTOG (Cell Signaling #67774; 1:1,000 dilution); mouse anti-FLAG (GenScript custom order; 1:5,000 dilution). The following secondary antibodies were used at a 1:5,000 dilution: donkey anti-rabbit IgG-HRP (Cytiva NA934); sheep anti-mouse IgG-HRP (Cytiva NA931); goat anti-rat IgG-HRP (Thermo Fisher 31470); rabbit anti-guinea pig IgG-HRP (Thermo Fisher 614620).

### Purification of material for laser trap assays

The protocol for immunoprecipitation described above was followed and approximately 5-15 g of cell powder was used for each sample. Because beads were divided across multiple tubes for the wash steps at this scale, samples were pooled together after the 5^th^ wash step through an additional 1 mL wash with Buffer H 0.15 supplemented with protease inhibitors. After pooling, beads were incubated in 1/10 the initial bead volume (i.e., 50 μL elution volume for 500 μL initial bead volume) with 1.67 mg/mL 3xFLAG peptide prepared in Buffer H 0.15 supplemented with protease inhibitors for approximately 40 min at room temperature with gentle agitation. The resulting elution was gently but thoroughly mixed, divided into 3 μL aliquots, snap-frozen in liquid nitrogen, and stored at -80 °C. To estimate protein concentration, 3 aliquots (approximately 9 μL volume) were thawed on ice, mixed with 3 μL of 4X NuPAGE LDS sample buffer and 1.2 μL of β-mercaptoethanol, and heated at 95 °C for 3 min before slowly cooling to room temperature. Bovine serum albumin (BSA) standards ranging from 1-80 ng of protein were prepared by dilution in Buffer H 0.15 from a 2 mg/mL stock (Thermo Fisher 23210). BSA standards were similarly mixed with 4X NuPAGE LDS sample buffer and β-mercaptoethanol and heated at 95 °C for 3 min before slowly cooling to room temperature. The entire kinetochore sample or BSA standard was run on a 4-12% NuPAGE Bis-Tris gel in 1X MES-SDS running buffer at a constant 120 V before staining with SYPRO Ruby. The typical concentration of CENP-C kinetochore material purified under these conditions was estimated at ∼4 μg/mL.

### Benzonase purification

The plasmid encoding *Serratia marcescens* NucA (Benzonase) was a gift from Florence Pojer (Addgene 218190). A TEV protease site was introduced between the carboxy terminus of NucA and the 10xHis tag by PCR linearization and Gibson assembly (NEB E2611) to generate plasmid pSB3790, which was confirmed by Plasmidsaurus sequencing. Benzonase was batch purified using immobilized metal affinity chromatography. Chemically competent BL21(DE3) were transformed with pSB3790 and grown on LB-agar + 50 μg/mL kanamycin plates at 37 °C. The following day, 3 mL cultures of 2xTY + 50 μg/mL kanamycin were inoculated with individual colonies and grown for approximately 8 hours at 37 °C and 250 rpm. Approximately 500 μL of starter culture was used to initiate 1 x 250 mL culture of super broth + 50 μg/mL kanamycin, which was grown for approximately 17 hours at 37 °C and 250 rpm. The OD_600_ for the overnight culture was measured and the culture was diluted to 4 x 1 L cultures of OD_600_ ∼1 with super broth + 50 μg/mL kanamycin. Diluted cultures were grown at 18 °C and 250 rpm for 3 hours, 0.5 mM IPTG was added to each culture, and cultures were grown for approximately 18 hours at 18 °C and 250 rpm. Cultures were pooled together, divided amongst 6 x 1L centrifuge bottles, and harvested by centrifugation for 10 min at 9200*g*, 4 °C. After centrifugation, the supernatant was decanted and each pellet was resuspended with 40 mL resuspension buffer (50 mM Tris-HCl, pH 7.5; 300 mM NaCl; 20 mM imidazole; 1 mM DTT; and 2 mM PMSF; DTT and PMSF were freshly added before use). Resuspended pellets were pooled together, distribute between 50 mL conical tubes, snap-frozen in liquid nitrogen, and stored at -80 °C. Frozen bacterial suspensions were rapidly thawed in lukewarm water and pooled together in a beaker, the beaker was set inside an ice water bath and cells were lysed by sonication (QSonica Q500) at 100% amplitude for 5 x 1 min cycles. The 1 min sonication cycle was set to [1 sec ‘on’, 2 sec ‘off’], and the suspension was gently mixed and allowed to cool for 1 min between cycles. The resulting lysate was clarified by centrifugation for 30 min at 16,000*g* and 4 °C. Clarified lysate was pooled, mixed with HisPur^TM^ Ni-NTA resin (Thermo Fisher 88221) pre-equilibrated with resuspension buffer (8 mL of 50% slurry that was pre-equilibrated with 40 mL of resuspension buffer), and incubated with end-over-end mixing for 1.5 hours at 4°C. After incubation, the suspension was added to a 100 mL gravity column (BioRad) and allowed to flow-through. The packed column was then washed sequentially with 100 mL of resuspension buffer, low-salt-ATP-RNAse A buffer (50 mM HEPES-KOH, pH 7.5; 100 mM KAc, 2 mM MgAc, 1 mM DTT, 1 mM ATP, and 100 μg/mL RNAse A), high-salt buffer (50 mM Tris-HCl, pH 7.5; 1 M NaCl; 20 mM imidazole; and 1 mM DTT), and resuspension buffer. Bound proteins were eluted with elution buffer (50 mM Tris-HCl, pH 7.5; 300 mM NaCl; 500 mM imidazole; 10% glycerol; and 1 mM DTT), fractions were collected, A_260_ was measured, and peak fractions were pooled together. Peak fractions were desalted with multiple PD-10 desalting columns (Cytiva 17-0851-01) equilibrated with Benzonase storage buffer (20 mM Tris-HCl, pH 8.0; 20 mM NaCl; 2 mM MgCl_2_; and 10% glycerol), eluted with Benzonase storage buffer, and cleaved overnight at 4 °C with TEV protease (GenScript Z03030-10K). His tag-free Benzonase was recovered by incubating the entire cleavage reaction with 3 mL Ni-charged magnetic beads (GenScript L00295) pre-equilibrated with Benzonase storage buffer for 2 hours at 4 °C with end-over-end rotation. The unbound fraction was recovered, concentrated and exchanged into Benzonase storage buffer using a 10K MWCO centrifuge filter (Sigma UFC901008), snap-frozen, and stored at -80 °C. The resulting Benzonase had a concentration of ∼1 mg/mL and an activity of approximately 400-500 U/μL.

### SYPRO Ruby staining of SDS-PAGE gels

The staining protocol largely followed the manufacturer’s recommendations for SYPRO Ruby SDS-PAGE gel staining (Thermo Fisher S12000). SDS-PAGE gels were removed from the plastic running cassette and incubated overnight (16-20 hours) with 100 mL of fixing solution (50% methanol/7% acetic acid (v/v)); the fixing solution was exchanged one time, typically after 2-3 hours of initial incubation. After fixation, SDS-PAGE gels were stained according to the rapid staining protocol described by the manufacturer. After staining, SDS-PAGE gels were destained through 2 x 20-minute incubations with 100 mL destaining solution (10% methanol/7% acetic acid (v/v)), followed by 3 x 10-minute incubations with 100 mL deionized water. After deionized water rinses, gels were imaged with a ChemiDoc MP Imaging System using the standard SYPRO Ruby settings.

### Laser trap assays

#### Instrumentation

Laser trap experiments were performed on a custom-built instrument that has been previously described^70^. A near-infrared (1064 nm) trapping laser (Spectra-Physics BL-106C), multi-axis piezo stage (Physik Instrumente P-517.3CD), and position-sensitive photodetector (Pacific Silicon Sensor DL100-7-PCBA2) were incorporated into an inverted light microscope (Nikon; Ti-U). Prior to measurements, the position calibration of the trap was determined by raster scanning coverglass-bound beads and fitting photodetector response to a 5^th^-order polynomial. Trap stiffness was determined in 2 principal directions by averaging the stiffness determined from Stokes’ drag, equipartition, and power-spectrum fitting. Force ramp experiments utilized the following stiffness calibrations: *k* = 0.107 pN/nm (*k_x_* = 0.107, *k_y_* = 0.067) and *k* = 0.165 pN/nm (*k_x_* = 0.165, *k_y_* = 0.101). Force clamp experiments utilized the following stiffness calibration: *k* = 0.054 pN/nm (*k_x_* = 0.054, *k_y_* = 0.033). During measurement, bead-trap separation data and stage position were samples at 40 kHz, anti-alias filtered to 20 kHz (Krohn-Hite Model 3384), and decimated to 200 Hz before saving to disc. The force ramp measurement was controlled by custom LabView software (National Instruments), which updated the stage position at 50 Hz to achieve a ramp rate of 0.25 pN/sec. Force clamp measurements used the same software with stage position used to maintain a constant force.

#### Preparation of anti-His trapping beads

Anti-His trapping beads were prepared from streptavidin-functionalized polystyrene beads with average diameter of 350 nm (Spherotech SVP-03-10). Streptavidin beads were diluted from an initial stock concentration of 1% w/v to 0.125% w/v in 1.25X BRB80 (100 mM K-PIPES, 1.25 mg/mL MgCl_2_, 1.25 mM EGTA, pH ∼6.8) and sonicated (BioLogics 3000MP) at 80% intensity for 5 min in an ice water bath. Biotinylated anti-His antibody (R&D Systems BAM050) was subsequently added at a final concentration of ∼55 μg/mL; this adjusted the concentration of streptavidin beads to 0.1% w/v and adjusted the concentration of BRB80 to 1X (80 mM K-PIPES, 1 mg/mL MgCl_2_, 1 mM EGTA, pH ∼6.8). Streptavidin beads were incubated with anti-His antibody for 1 hr at 4 °C with end-over-end rotation. Following incubation, the volume of beads was adjusted to 500 μL with bead wash buffer (1X BRB80; 8 mg/mL bovine serum albumin (Sigma A7906); 1 mM DTT (Fisher BP172-5)) and beads were pelleted by centrifugation at 13,200 rpm for 9 min at 4 °C. The supernatant was gently aspirated, beads were gently resuspended with 500 μL of bead wash buffer, and resuspended beads were sonicated for 1 min at 58% intensity in an ice water bath; this was repeated for a total of 6 wash cycles. After the final wash cycle, beads were resuspended in 225 μL of bead wash buffer to yield a concentration of ∼0.1% w/v. Beads were stored at 4 °C with constant end-over-end rotation and were used within 1-3 months.

#### Bead binding assay

Anti-His trapping beads stored at ∼0.1% w/v were mixed thoroughly, diluted 5-fold with assay buffer (1X BRB80; 2 mg/mL κ-casein) to a concentration of ∼0.02% w/v, and sonicated (BioLogics 3000MP) for 2 min at 58% intensity in an ice bath. Aliquots of material from untagged or 3xFLAG-(6xHis)-CENP-C purifications were thawed on ice and mixed gently yet thoroughly before dilution with assay buffer, or mixing directly with anti-His trapping beads. Equal volumes of purified material and 0.02% w/v anti-His trapping beads were combined, mixed gently yet thoroughly, and incubated for approximately 1 hr at 4 °C with end-over-end rotation. During this incubation, a microscope slide was prepared with coverglass-anchored dynamic microtubules.

Microscope slides (Thermo Scientific #3011) and #1.5 coverglass (Electron Microscopy Sciences 71887-32) were cleaned for 5 minutes in a plasma cleaner (Harrick PDC-001). Assembled slides were fashioned by forming a small channel (∼3 mm wide) with double-sided tape (Scotch 662) on the microscope slide and placing the coverglass on top of the double-sided tape, perpendicular to the long axis of the slide. The assembled slide was warmed in a 42 °C dry oven for approximately 25 min before proceeding. To prepare coverglass-anchored dynamic microtubules, 10 μL of pre-warmed (37 °C) 1 mg/mL biotinylated bovine serum albumin (Thermo Fisher 29130) was introduced into the channel and incubated for approximately 15 min at room temperature. Biotinylated bovine serum albumin was removed by washing with 100 μL of pre-warmed 1X BRB80 and 25 μL of pre-warmed 1 mg/mL avidin DN (Vector A-3100-1) was subsequently introduced to the channel and incubated for approximately 5 min at room temperature. Unbound avidin DN was removed by washing with 100 μL of pre-warmed 1X BRB80 and 100 μL of pre-warmed biotinylated GMPCPP microtubule seeds were introduced to the channel and incubated for approximately 5-10 min at room temperature. Unbound microtubule seeds were removed by washing with 100 μL of pre-warmed growth buffer (1X BRB80; 1 mM GTP; 2 mg/mL κ-casein). Microtubule polymerization was initiated by the addition of 25 μL of growth buffer supplemented with 15-20 μM bovine brain tubulin and a glucose oxidase oxygen scavenging system (0.8 mM DTT; 20 mM D-glucose (Sigma G8270); 125 U/mL glucose oxidase (Sigma 345386); 420 U/mL catalase (Sigma 209261); and 20 μg/mL biotinylated bovine serum albumin) into the channel and incubation for approximately 20-30 sec on a 30 °C heat block. Anti-His trapping beads incubated with material from untagged or 3xFLAG-(6xHis)-CENP-C purifications were sonicated for approximately 25-30 sec at 25% intensity in an ice bath, diluted into growth buffer supplemented with bovine brain tubulin and oxygen scavenging system as described above for a final volume of approximately 25 μL (approximate 8-fold dilution of anti-His trapping beads), and the entire volume was introduced into the channel. The channel was sealed with nail polish (Sally Hansen) and slides were mounted on the laser trap instrument.

Bead binding assays were conducted at room temperature in the same slides as force ramp experiments displayed in Figures 2, S2, 3, and S3. For these slides, data for bead binding was collected during the first 25-30 min of the 90 min data collection period for each slide. Beads were captured by the laser trap and placed in the vicinity of microtubule tips. The trapping laser was shuttered and beads that stably associated with microtubules for at least 3-5 sec were scored as ‘active’. Beads that did not bind microtubules in the initial trial were tested for a total of 2-4 additional trials and were scored as either ‘active’ if able to stably bind in one of these trials or ‘inactive’ if there was no evidence of stable binding. The fraction of active beads was calculated as *f* = (number of active beads) / (number of active beads + number of inactive beads). Error estimates of bead binding fractions were calculated as 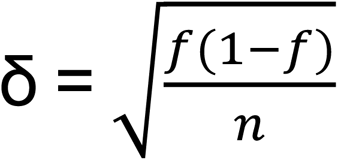, where *f* is the fraction of active beads and *n* is the total number of beads tested for each condition^74^.

#### Force ramp assay

Kinetochore-decorated beads and microscope slide chambers with coverglass-anchored dynamic microtubules were prepared as described above in ‘*Bead binding assays*.’ Data collection occurred over a period of approximately 90 min at room temperature. Data was collected using both free beads and beads that were prebound to microtubules. Beads were captured with the laser trap and positioned at the microtubule plus end tip. After establishing binding, beads were subjected to an approximately 1 pN preload force. Beads that survived initial binding but did not survive the preload period were noted but not included in rupture force distributions or analysis. Beads that survived the preload were subjected to a 0.25 pN/sec force ramp, which was allowed to proceed until there was i) a rupture event, ii) the attachment exceeded the trap limit, or iii) the measurement was otherwise interrupted (e.g., debris was captured by the trap or the microtubule detached from the coverglass surface).

Data were analyzed using custom written software in IgorPro (Wavemetrics)^70^. Following rupture events, the bead was held in the laser trap for an additional 2-3 sec to determine the zero-force stage position. Force ramp trials were evaluated by examining individual traces and the rupture force for each trial was determined by selecting the data point sampled just before the bead detached from the microtubule. In the event a force ramp trial did not terminate in a rupture event (e.g., the attachment survived the maximum ramp force), then the baseline stage position prior to initiating the preload was used to approximate the maximum force sustained by an attachment. Only force ramp trials terminating in a rupture event were used to determine the mean rupture force. Force ramp trials surviving the preload with acceptable data quality (i.e., clear rupture or other termination event) were included in the survival analysis where non-rupture events are displayed as censored events.

#### Monoclonal antibody 9G3 treatment of purified kinetochores

For experiments performed with monoclonal antibody 9G3 (Thermo Fisher MA1-23308) or mouse IgG2a control (Thermo Fisher 02-6200) pre-treatment, a 3 μL aliquot of concentrated 3xFLAG-6xHis-CENP-C kinetochore material was thawed on ice and mixed gently yet thoroughly. One (1) μL of 1 mg/mL 9G3 or mouse IgG2a was added to the thawed kinetochore aliquot, mixed gently yet thoroughly, and the mixture was incubated with end-over-end rotation for approximately 1 hr at 4 °C. The final concentration of antibody under these conditions was approximately 250 μg/mL and the final concentration of kinetochore material was approximately 3 μg/mL, resulting in an approximately 40-fold molar excess of antibody in solution. At the end of the incubation period, the entire mixture was mixed with an equal volume of anti-His trapping beads and processed as described above for bead binding and force ramp assays. Results depicted in Figures 2 and S2 were performed by treatment of ‘Batch 1’ 3xFLAG-6xHis-CENP-C kinetochore material.

#### Lattice drag assay

Kinetochore-decorated beads and microscope slide chambers with coverglass-anchored dynamic microtubules were prepared as described above in ‘*Bead binding assays*.’ Kinetochore particles were diluted with assay buffer immediately prior to mixing with anti-His trapping beads such that the bead binding fraction was approximately 0.2. Data collection conditions were similar to those for force ramp assays (conducted over a period of approximately 90 min at room temperature and both free beads and beads prebound to microtubules were used). After positioning a bead on the microtubule lattice, the specimen stage was moved parallel to the longitudinal axis of the microtubule to apply a constant force of approximately 0.5-1.5 pN. Beads were transited approximately 500-1,000 nm before the direction was reversed. Alternating pulls along the microtubule lattice were repeated multiple times for each bead-microtubule pair. Data were analyzed using custom written software in IgorPro and sliding velocities were determined using linear regression.

#### Force clamp assay

Kinetochore-decorated beads and microscope slide chambers with coverglass-anchored dynamic microtubules were prepared as described above in ‘*Bead binding assays*’. Kinetochore particles were diluted 30-fold with assay buffer immediately prior to mixing with anti-His trapping beads. Data collection conditions were similar to those for force ramp assays (conducted over a period of approximately 90 min at room temperature and both free beads and beads prebound to microtubules were used). Fifteen to twenty (15-20) beads were sampled at the beginning of the data collection period to check that the bead binding fraction was approximately 0.2. After positioning at the microtubule plus end tip, beads were subjected to a 1 pN preload force and beads surviving the preload were subjected to a 0.25 pN/sec force ramp to achieve the desired clamp force ranging from 1-2 pN. The force clamp was maintained by feedback control of the specimen stage. Events lasted until the bead detached from the microtubule tip or the event was otherwise interrupted (e.g., debris captured by the laser trap). Following bead detachment from the microtubule, the bead was held in the laser trap for 2-3 sec to establish a zero-force stage position. Data were analyzed using custom written software in IgorPro. Periods of microtubule assembly and disassembly were scored by visual inspection of individual traces and velocities were determined by linear regression. Microtubule shortening events were determined by the following criteria: i) rapid stage movement toward the trap (on the order of 40-50 nm/sec) and ii) stage movement over a distance of at least 50 nm; similar criteria have previously been used for scoring microtubule shortening events^11^.

### Statistical analysis and data presentation

Analyzed data generated from IP-mass spectrometry and laser trap experiments were compiled in Excel (Microsoft) and plotted in Prism (GraphPad). Statistical analysis tools available in Prism were used for significance testing; tests and significance values are reported in the corresponding figure legends. The Poisson functions for binding by one or more, or two or more, particles were entered as user-defined functions in Prism. Claude Science (Anthropic) was used to run Python scripts for generating the waterfall plots of mass spectrometry abundance values displayed in Figure S1B. ChimeraX^90^ was used to generate the colored structural model of PDB 9N9G displayed in Figure S2C.

## ACKNOWLEDGMENTS

The authors thank members of the Biggins and Asbury labs for helpful discussions and comments on the manuscript. The authors thank T.P. Nguyen (Seattle, WA) for helpful discussions surrounding CRISPR-Cas9 genome engineering and for providing ART558 and AZD7648. We acknowledge assistance from the Proteomics & Metabolomics Shared Resource of the Fred Hutch/University of Washington Cancer Consortium.

## AUTHOR CONTRIBUTIONS

Conceptualization: A.R.F., C.L.A, and S.B.; Methodology: A.R.F., N.A.H., C.L.A., and S.B.; Investigation: A.R.F. and N.A.H.; Data curation: A.R.F., C.L.A, and S.B.; Resources: C.L.A. and S.B.; Validation: A.R.F., N.A.H., C.L.A., and S.B.; Visualization: A.R.F.; Formal analysis: A.R.F. and N.A.H.; Project administration: A.R.F., C.L.A., and S.B.; Supervision: A.R.F., C.L.A., and S.B.; Software: C.L.A.; Writing – original draft: A.R.F., C.L.A., and S.B.; Writing – reviewing and editing: A.R.F., C.L.A., and S.B.; Funding acquisition: A.R.F., C.L.A., and S.B.

## DATA AND CODE AVAILABILITY

The data presented in this study are available as supplemental information. Custom IgorPro analysis software and raw data from laser trap experiments will be uploaded to Zenodo. Mass spectrometry files have been uploaded to MassIVE under accession MSV000104084 and will be made public upon manuscript acceptance. Unique reagents are available upon request from the corresponding authors.

---

**Figure S1:**
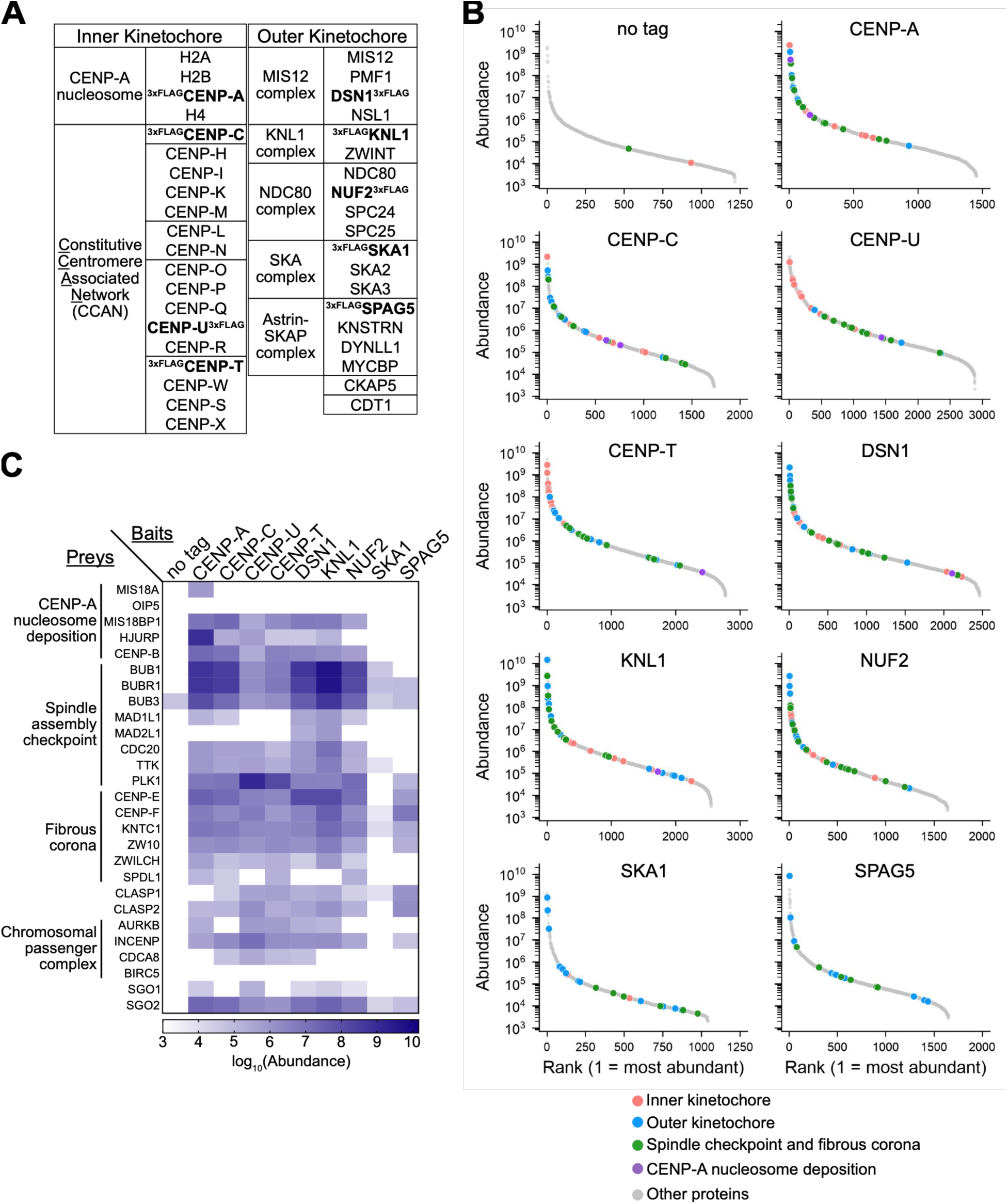
Purification of multiple handles isolates kinetochore complexes and kinetochore-associated proteins. **A)** Table of human kinetochore components. Components used as handles for immunopurification experiments are indicated in bold. **B)** Waterfall plots of label-free quantification abundance values from IP-mass spectrometry analysis. **C)** Heat map of label-free quantification abundance values from IP-mass spectrometry analysis. Proteins that were not detected were assigned an arbitrary value of 1E3.

**Figure S2:**
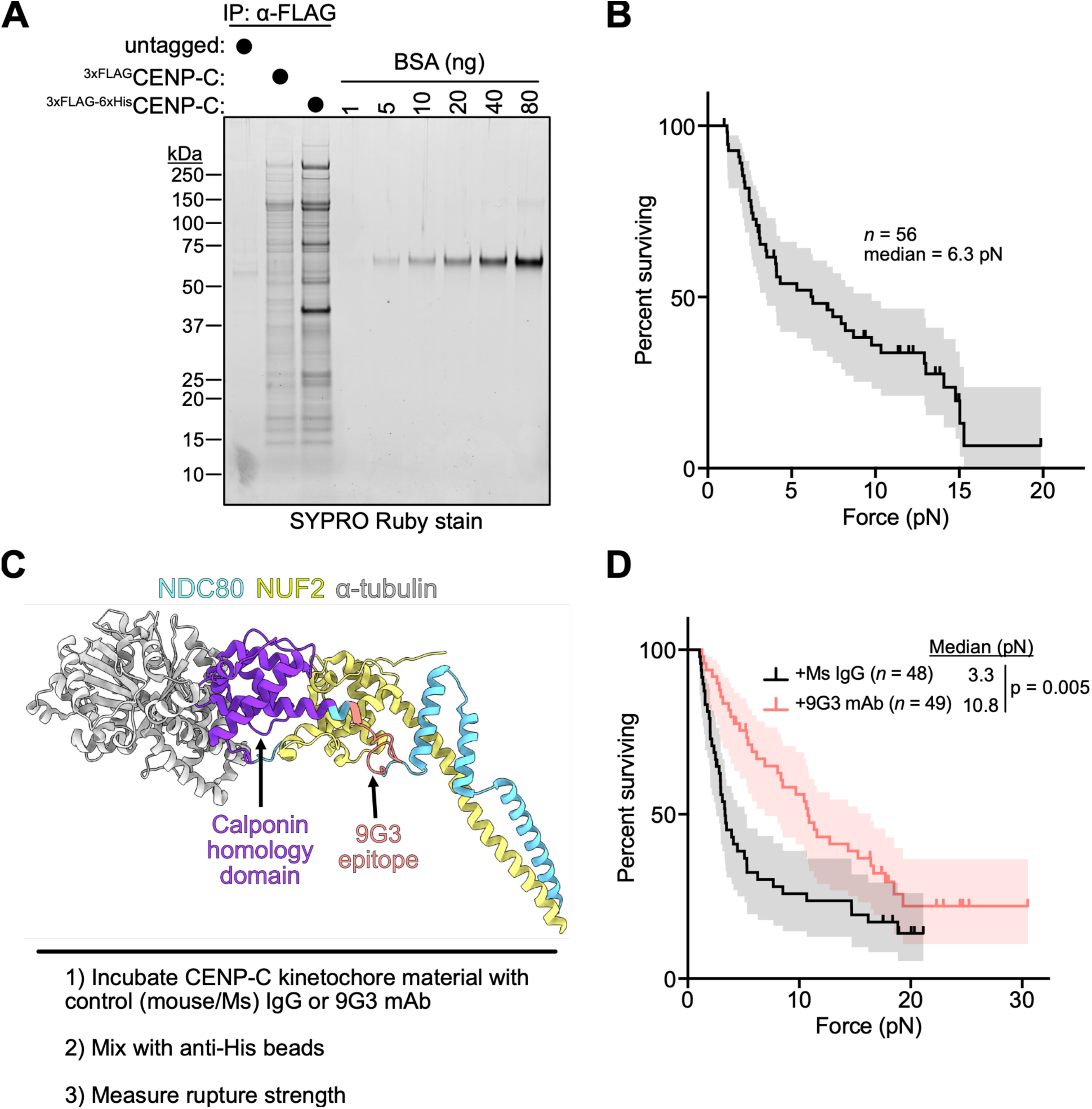
CENP-C-purified kinetochore complexes form load-bearing attachments to dynamic microtubule tips that depend on NDC80. **A)** SYPRO Ruby-stained SDS-PAGE gel of indicated anti-FLAG immunopurifications. **B)** Kaplan-Meier distribution of force ramp events from Figure 2D. **C)** Structural model of an NDC80:NUF2 heterodimer bound to an α-tubulin monomer (PDB: 9N9G)^71^ with approach for antibody treatment of kinetochore complexes and testing in the optical trap. **D)** Kaplan-Meier distribution of force ramp events from Figure 2E. Censored events in B) and D) are indicated by tick marks and shaded areas represent 95% confidence intervals. Statistical significance in D) was assessed by Mantel-Cox test. BSA = bovine serum albumin; IgG = immunoglobulin; mAb = monoclonal antibody.

**Figure S3:**
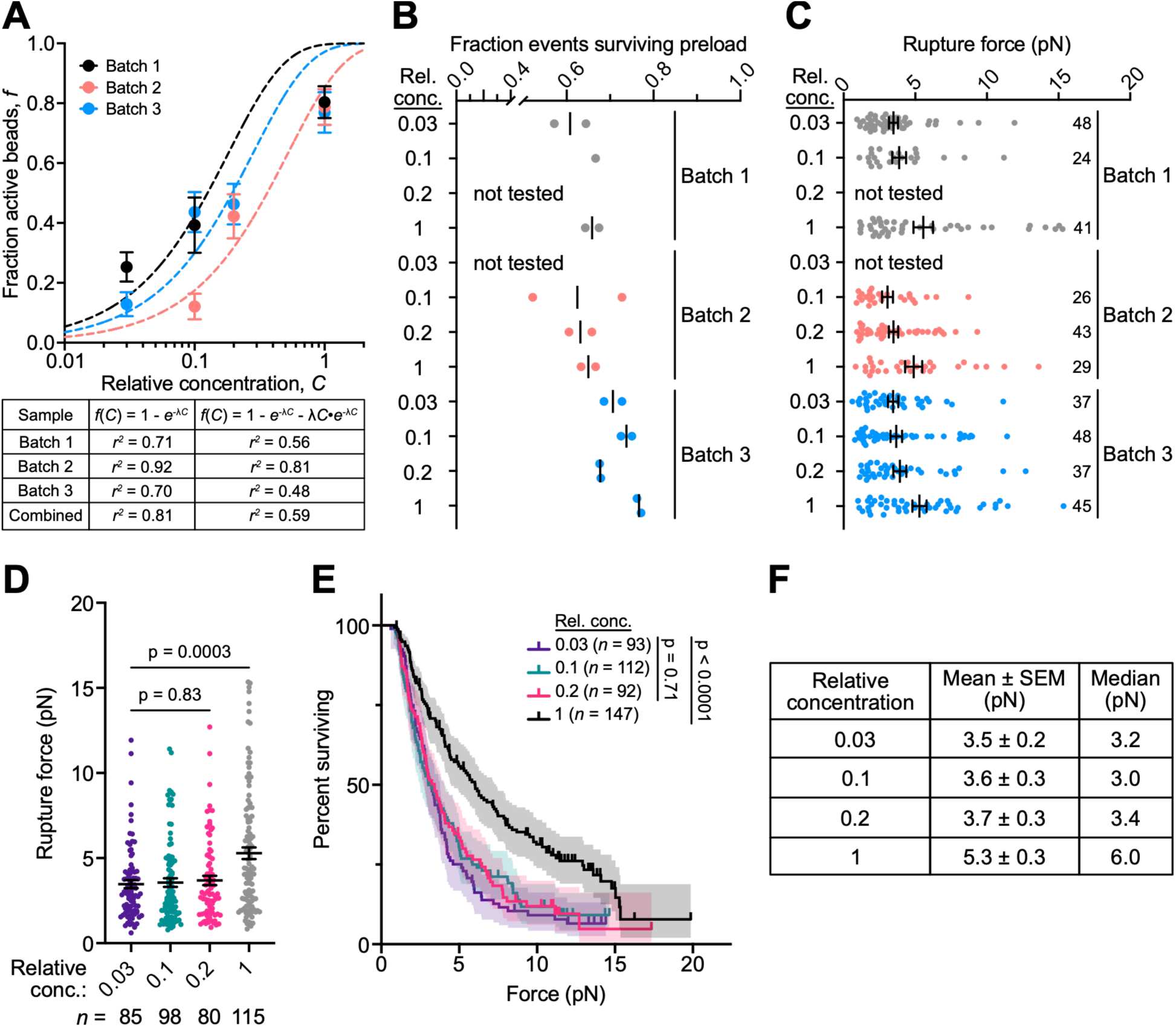
Single human kinetochore particles support load-bearing attachments to microtubule tips. **A)** *Top:* Fraction of beads that bound microtubule tips, *f*, versus relative concentration, *C*, for each batch of CENP-C-purified kinetochore particles. Data are plotted as *f* ± (*f*(1-*f*)/*n*)^1/2^ and the dashed line is the curve fit of *f(C) =* 1 – e^-λ*C*^. *Bottom:* Table of *r^2^* values from Poisson distribution curve fits. **B)** Fraction of force ramp events that survived the ∼1 pN preload force. Dots represent the fraction of events at each relative concentration from two independent slides and bars represent the mean. **C)** Rupture force distributions for each batch and relative concentration of CENP-C-purified kinetochore particles. The number of ruptures, *n*, for each distribution is indicated between the individual points and the | Batch label. **D)** Rupture force distributions for the combined dataset of CENP-C-purified kinetochore particles. **E)** Kaplan-Meier distribution of force ramp events for the combined dataset of CENP-C-purified kinetochore particles. Censored events are indicated by tick marks and shaded areas represent 95% confidence intervals. **F)** Table of descriptive statistics for the data displayed in E) and F). Data in C) and E) are plotted as mean ± SEM. Statistical significance in E) was assessed by Kruskal-Wallis test and Mantel-Cox test in F). Binding data in A) for Batch 1 are the same data displayed in Figure 2B for 3xFLAG-6xHis-CENP-C samples. Rupture force data in C) for undiluted Batch 1 (relative concentration = 1) are the same data displayed in Figure 2D.

**Figure S4:**
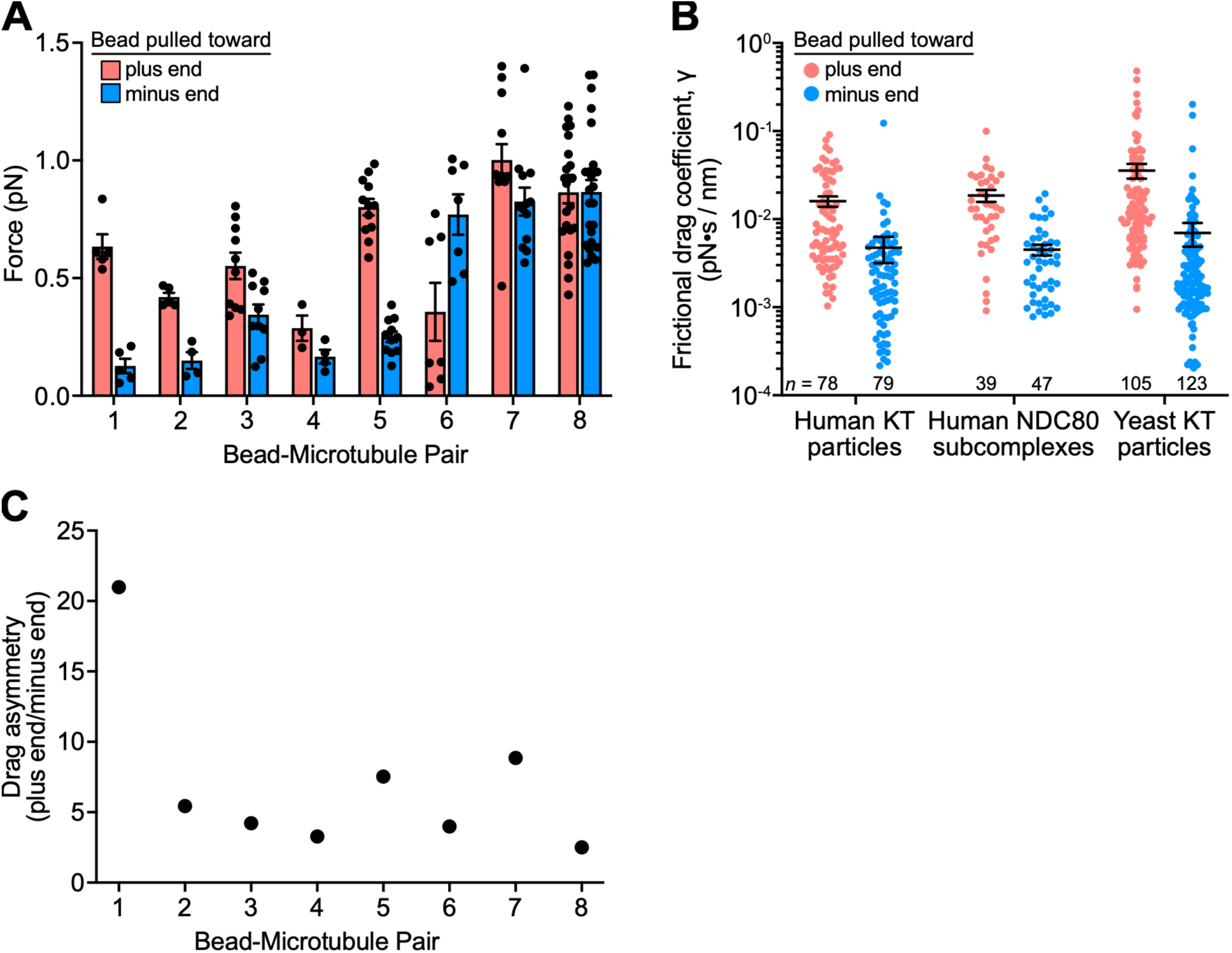
CENP-C-purified kinetochore particles grip the microtubule lattice with directionally asymmetric strength. **A)** Forces for plus and minus end-directed sliding events by bead-microtubule pair. Data are plotted as mean ± SEM and represent 3-24 sliding events in each direction. **B)** Comparison of frictional drag coefficients for native human kinetochore particles, recombinant human NDC80 subcomplexes, and native budding yeast kinetochore particles. Human kinetochore particle data are the same as those displayed in Figure 4D. Recombinant human NDC80 subcomplex and native budding yeast kinetochore particle data are from Larson *et al.*^19^ **C)** Drag asymmetry (defined as plus end drag coefficient/minus end drag coefficient) for each bead-microtubule pair. KT = kinetochore.

**Figure S5:**
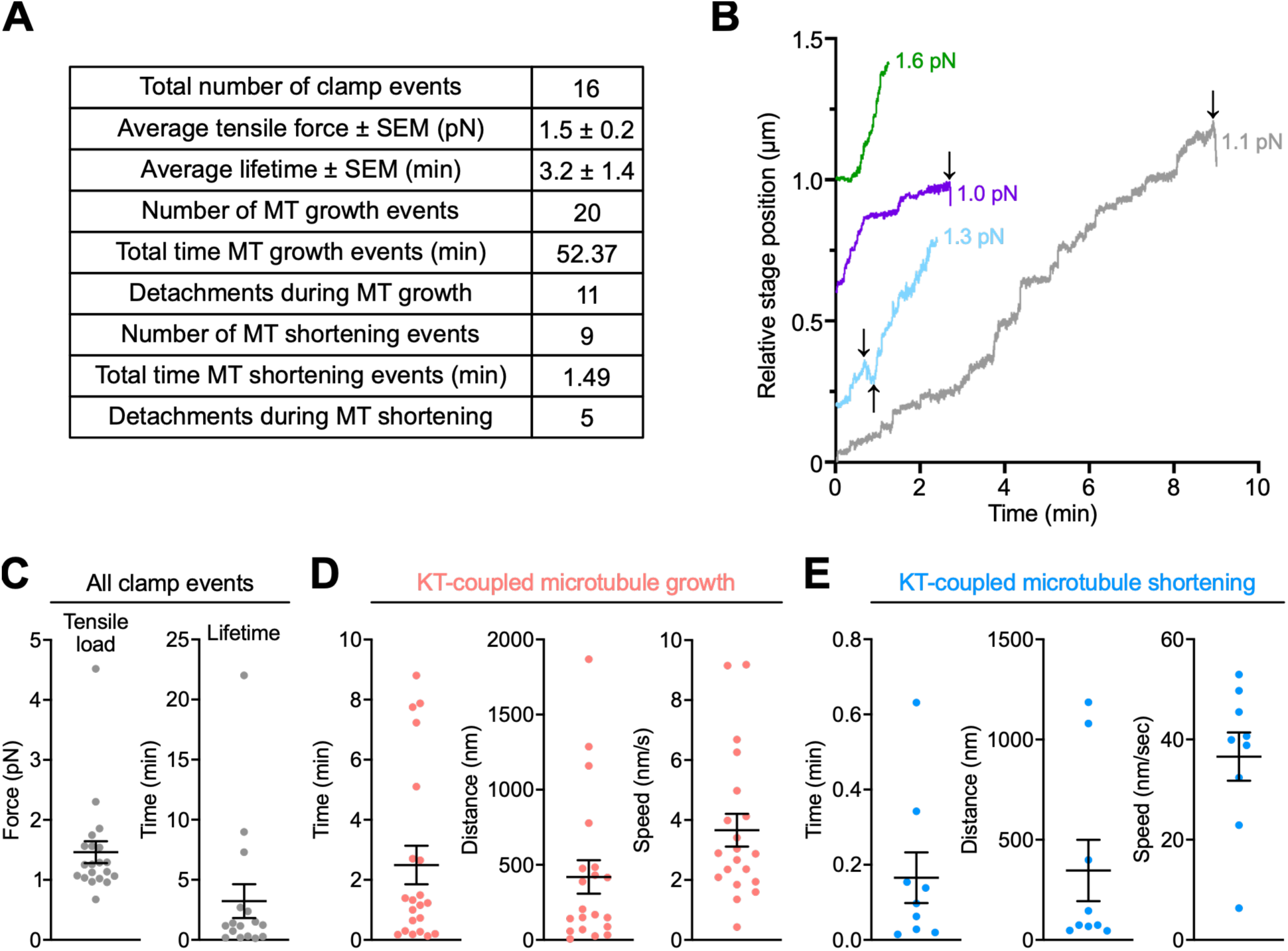
Descriptive measures for microtubule tip-coupling by single human kinetochore particles. **A)** Table of force clamp and microtubule dynamics parameters. **B)** Records of stage position versus time for tip-attached microbeads under the indicated tensile load. Arrows mark transitions between microtubule growth and shortening. **C)** Force (*left*) and lifetime (*right*) distributions for clamp events. **E and F)** Time, stage movement, and speed distributions for tip-coupled microtubule-driven growth and shortening events. Data are plotted as mean ± SEM.

## REFERENCES

1. Koshland, D.E., Mitchison, T.J. & Kirschner, M.W. Polewards chromosome movement driven by microtubule depolymerization in vitro. Nature 331, 499–504 (1988).

2. Coue, M., Lombillo, V.A. & McIntosh, J.R. Microtubule depolymerization promotes particle and chromosome movement in vitro. J Cell Biol 112, 1165–75 (1991).

3. Grishchuk, E.L., Molodtsov, M.I., Ataullakhanov, F.I. & McIntosh, J.R. Force production by disassembling microtubules. Nature 438, 384–8 (2005).

4. Nicklas, R.B. Measurements of the force produced by the mitotic spindle in anaphase. J Cell Biol 97, 542–8 (1983).

5. Brown, R.R., Huis In ’t Veld, P.J., Musacchio, A. & Straight, A.F. Structure and function of the centromere and inner kinetochore. Nat Rev Mol Cell Biol 27, 729–742 (2026).

6. Musacchio, A., Huis In ’t Veld, P.J., Brown, R.R. & Straight, A.F. Structure and function of the outer kinetochore. Nat Rev Mol Cell Biol 27, 743–762 (2026).

7. McAinsh, A.D. & Marston, A.L. The Four Causes: The functional architecture of centromeres and kinetochores. Annu Rev Genet 56, 279–314 (2022).

8. Cheeseman, I.M., Chappie, J.S., Wilson-Kubalek, E.M. & Desai, A. The conserved KMN network constitutes the core microtubule-binding site of the kinetochore. Cell 127, 983–97 (2006).

9. DeLuca, J.G. et al. Kinetochore microtubule dynamics and attachment stability are regulated by Hec1. Cell 127, 969–82 (2006).

10. Asbury, C.L., Gestaut, D.R., Powers, A.F., Franck, A.D. & Davis, T.N. The Dam1 kinetochore complex harnesses microtubule dynamics to produce force and movement. Proc Natl Acad Sci U S A 103, 9873–8 (2006).

11. Franck, A.D. et al. Tension applied through the Dam1 complex promotes microtubule elongation providing a direct mechanism for length control in mitosis. Nat Cell Biol 9, 832–7 (2007).

12. Powers, A.F. et al. The Ndc80 kinetochore complex forms load-bearing attachments to dynamic microtubule tips via biased diffusion. Cell 136, 865–75 (2009).

13. Helgeson, L.A. et al. Human Ska complex and Ndc80 complex interact to form a load-bearing assembly that strengthens kinetochore-microtubule attachments. Proc Natl Acad Sci U S A 115, 2740–2745 (2018).

14. Grishchuk, E.L. et al. The Dam1 ring binds microtubules strongly enough to be a processive as well as energy-efficient coupler for chromosome motion. Proc Natl Acad Sci U S A 105, 15423–8 (2008).

15. Schmidt, J.C. et al. The kinetochore-bound Ska1 complex tracks depolymerizing microtubules and binds to curved protofilaments. Dev Cell 23, 968–80 (2012).

16. Volkov, V.A., Huis In ’t Veld, P.J., Dogterom, M. & Musacchio, A. Multivalency of NDC80 in the outer kinetochore is essential to track shortening microtubules and generate forces. Elife 7(2018).

17. Akiyoshi, B. et al. Tension directly stabilizes reconstituted kinetochore-microtubule attachments. Nature 468, 576–9 (2010).

18. Gupta, A., Evans, R.K., Koch, L.B., Littleton, A.J. & Biggins, S. Purification of kinetochores from the budding yeast *Saccharomyces cerevisiae*. Methods Cell Biol 144, 349–370 (2018).

19. Larson, J.D. et al. Kinetochores grip microtubules with directionally asymmetric strength. J Cell Biol 224(2025).

20. Hayden, J.H., Bowser, S.S. & Rieder, C.L. Kinetochores capture astral microtubules during chromosome attachment to the mitotic spindle: direct visualization in live newt lung cells. J Cell Biol 111, 1039–45 (1990).

21. Rieder, C.L. & Alexander, S.P. Kinetochores are transported poleward along a single astral microtubule during chromosome attachment to the spindle in newt lung cells. J Cell Biol 110, 81–95 (1990).

22. Itoh, G. et al. Lateral attachment of kinetochores to microtubules is enriched in prometaphase rosette and facilitates chromosome alignment and bi-orientation establishment. Sci Rep 8, 3888 (2018).

23. Nicklas, R.B. How cells get the right chromosomes. Science 275, 632–7 (1997).

24. Cozma, C. & Westermann, S. Kinetochores get a grip! J Cell Biol 224(2025).

25. Long, A.F., Kuhn, J. & Dumont, S. The mammalian kinetochore-microtubule interface: robust mechanics and computation with many microtubules. Curr Opin Cell Biol 60, 60–67 (2019).

26. Dewar, H., Tanaka, K., Nasmyth, K. & Tanaka, T.U. Tension between two kinetochores suffices for their bi-orientation on the mitotic spindle. Nature 428, 93–7 (2004).

27. Sarangapani, K.K., Akiyoshi, B., Duggan, N.M., Biggins, S. & Asbury, C.L. Phosphoregulation promotes release of kinetochores from dynamic microtubules via multiple mechanisms. Proc Natl Acad Sci U S A 110, 7282–7 (2013).

28. Sarangapani, K.K. et al. Sister kinetochores are mechanically fused during meiosis I in yeast. Science 346, 248–51 (2014).

29. Miller, M.P., Asbury, C.L. & Biggins, S. A TOG protein confers tension sensitivity to kinetochore-microtubule attachments. Cell 165, 1428–1439 (2016).

30. Gutierrez, A. et al. Cdk1 phosphorylation of the Dam1 complex strengthens kinetochore-microtubule attachments. Curr Biol 30, 4491–4499 e5 (2020).

31. Sarangapani, K.K., Koch, L.B., Nelson, C.R., Asbury, C.L. & Biggins, S. Kinetochore-bound Mps1 regulates kinetochore-microtubule attachments via Ndc80 phosphorylation. J Cell Biol 220(2021).

32. de Regt, A.K., Clark, C.J., Asbury, C.L. & Biggins, S. Tension can directly suppress Aurora B kinase-triggered release of kinetochore-microtubule attachments. Nat Commun 13, 2152 (2022).

33. Maitra, N., Edwards, D.T., Hu, C., Asbury, C.L. & Biggins, S. Kinetochore-microtubule attachments are strengthened by Cnn1 stabilization of Stu2. bioRxiv (2026).

34. Biggins, S. The composition, functions, and regulation of the budding yeast kinetochore. Genetics 194, 817–46 (2013).

35. Winey, M. et al. Three-dimensional ultrastructural analysis of the Saccharomyces cerevisiae mitotic spindle. J Cell Biol 129, 1601–15 (1995).

36. McEwen, B.F., Heagle, A.B., Cassels, G.O., Buttle, K.F. & Rieder, C.L. Kinetochore fiber maturation in PtK1 cells and its implications for the mechanisms of chromosome congression and anaphase onset. J Cell Biol 137, 1567–80 (1997).

37. Dudka, D. et al. Complete microtubule-kinetochore occupancy favours the segregation of merotelic attachments. Nat Commun 9, 2042 (2018).

38. Zinkowski, R.P., Meyne, J. & Brinkley, B.R. The centromere-kinetochore complex: a repeat subunit model. J Cell Biol 113, 1091–110 (1991).

39. Suzuki, A., Badger, B.L. & Salmon, E.D. A quantitative description of Ndc80 complex linkage to human kinetochores. Nat Commun 6, 8161 (2015).

40. Weir, J.R. et al. Insights from biochemical reconstitution into the architecture of human kinetochores. Nature 537, 249–253 (2016).

41. Zaytsev, A.V., Sundin, L.J., DeLuca, K.F., Grishchuk, E.L. & DeLuca, J.G. Accurate phosphoregulation of kinetochore-microtubule affinity requires unconstrained molecular interactions. J Cell Biol 206, 45–59 (2014).

42. Dong, Y., Vanden Beldt, K.J., Meng, X., Khodjakov, A. & McEwen, B.F. The outer plate in vertebrate kinetochores is a flexible network with multiple microtubule interactions. Nat Cell Biol 9, 516–22 (2007).

43. Navarro, A.P. & Cheeseman, I.M. Kinetochore assembly throughout the cell cycle. Semin Cell Dev Biol 117, 62–74 (2021).

44. Johnston, K. et al. Vertebrate kinetochore protein architecture: protein copy number. J Cell Biol 189, 937–43 (2010).

45. Alushin, G.M. et al. The Ndc80 kinetochore complex forms oligomeric arrays along microtubules. Nature 467, 805–10 (2010).

46. Huis In ’t Veld, P.J., et al. Molecular basis of outer kinetochore assembly on CENP-T. Elife 5(2016).

47. Petrovic, A. et al. Structure of the MIS12 complex and molecular basis of its interaction with CENP-C at human kinetochores. Cell 167, 1028–1040 e15 (2016).

48. Pesenti, M.E. et al. Reconstitution of a 26-subunit human kinetochore reveals cooperative microtubule binding by CENP-OPQUR and NDC80. Mol Cell 71, 923–939 e10 (2018).

49. Walstein, K. et al. Assembly principles and stoichiometry of a complete human kinetochore module. Sci Adv 7(2021).

50. Pesenti, M.E. et al. Structure of the human inner kinetochore CCAN complex and its significance for human centromere organization. Mol Cell 82, 2113–2131 e8 (2022).

51. Polley, S. et al. Structure of the human KMN complex and implications for regulation of its assembly. Nat Struct Mol Biol 31, 861–873 (2024).

52. Niu, Y., et al. Molecular basis of cooperative assembly of the Ndc80-Ska kinetochore complex on microtubules. bioRxiv (2026).

53. Yatskevich, S. et al. Structure of the human inner kinetochore bound to a centromeric CENP-A nucleosome. Science 376, 844–852 (2022).

54. Yatskevich, S., Yang, J., Bellini, D., Zhang, Z. & Barford, D. Structure of the human outer kinetochore KMN network complex. Nat Struct Mol Biol 31, 874–883 (2024).

55. Yu, C. et al. Models for the architecture of the human inner kinetochore on centromeric alpha-satellite CENP-A nucleosome arrays. Nat Commun 17(2026).

56. Radhakrishnan, R.M., Stokes, L., Day, M., Huis In ’t Veld, P.J. & Volkov, V.A. Microtubule end stabilisation by cooperative oligomers of Ska and Ndc80 complexes. EMBO J 45, 2905–2937 (2026).

57. Huis In ’t Veld, P.J., Volkov, V.A., Stender, I.D., Musacchio, A. & Dogterom, M. Molecular determinants of the Ska-Ndc80 interaction and their influence on microtubule tracking and force-coupling. Elife 8(2019).

58. De Brabander, M.J., Van de Veire, R.M., Aerts, F.E., Borgers, M. & Janssen, P.A. The effects of methyl (5-(2-thienylcarbonyl)-1H-benzimidazol-2-yl) carbamate, (R 17934; NSC 238159), a new synthetic antitumoral drug interfering with microtubules, on mammalian cells cultured in vitro. Cancer Res 36, 905–16 (1976).

59. McAinsh, A.D. & Kops, G. Principles and dynamics of spindle assembly checkpoint signalling. Nat Rev Mol Cell Biol 24, 543–559 (2023).

60. London, N., Ceto, S., Ranish, J.A. & Biggins, S. Phosphoregulation of Spc105 by Mps1 and PP1 regulates Bub1 localization to kinetochores. Curr Biol 22, 900–6 (2012).

61. Yamagishi, Y., Yang, C.H., Tanno, Y. & Watanabe, Y. MPS1/Mph1 phosphorylates the kinetochore protein KNL1/Spc7 to recruit SAC components. Nat Cell Biol 14, 746–52 (2012).

62. Shepperd, L.A. et al. Phosphodependent recruitment of Bub1 and Bub3 to Spc7/KNL1 by Mph1 kinase maintains the spindle checkpoint. Curr Biol 22, 891–9 (2012).

63. Jurasin, A.C., Frank, A.R. & Biggins, S. Proteomics reveals extensive phosphoregulation of outer kinetochore protein KNL1. MicroPubl Biol 2026(2026).

64. Sacristan, C. et al. Dynamic kinetochore size regulation promotes microtubule capture and chromosome biorientation in mitosis. Nat Cell Biol 20, 800–810 (2018).

65. Kops, G. & Gassmann, R. Crowning the Kinetochore: The fibrous corona in chromosome segregation. Trends Cell Biol 30, 653–667 (2020).

66. Magidson, V. et al. Adaptive changes in the kinetochore architecture facilitate proper spindle assembly. Nat Cell Biol 17, 1134–44 (2015).

67. Hanisch, A., Sillje, H.H. & Nigg, E.A. Timely anaphase onset requires a novel spindle and kinetochore complex comprising Ska1 and Ska2. EMBO J 25, 5504–15 (2006).

68. Herman, J.A., Miller, M.P. & Biggins, S. chTOG is a conserved mitotic error correction factor. Elife 9(2020).

69. Schmidt, J.C. et al. Aurora B kinase controls the targeting of the Astrin-SKAP complex to bioriented kinetochores. J Cell Biol 191, 269–80 (2010).

70. Franck, A.D., Powers, A.F., Gestaut, D.R., Davis, T.N. & Asbury, C.L. Direct physical study of kinetochore-microtubule interactions by reconstitution and interrogation with an optical force clamp. Methods 51, 242–50 (2010).

71. Niu, Y. et al. Microtubules guide Aurora B substrate geometries for accurate chromosome segregation. Sci Adv 12, eaea2112 (2026).

72. Block, S.M., Goldstein, L.S. & Schnapp, B.J. Bead movement by single kinesin molecules studied with optical tweezers. Nature 348, 348–52 (1990).

73. Howard, J., Hudspeth, A.J. & Vale, R.D. Movement of microtubules by single kinesin molecules. Nature 342, 154–8 (1989).

74. Svoboda, K. & Block, S.M. Force and velocity measured for single kinesin molecules. Cell 77, 773–84 (1994).

75. Demidov, V.M., Gonchar, I.V., Tripathy, S.K., Ataullakhanov, F.I. & Grishchuk, E.L. Ndc80 complex, a conserved coupler for kinetochore-microtubule motility, is a sliding molecular clutch. Sci Adv 11, eadx0005 (2025).

76. Klare, K. et al. CENP-C is a blueprint for constitutive centromere-associated network assembly within human kinetochores. J Cell Biol 210, 11–22 (2015).

77. Kixmoeller, K., Tarasovetc, E.V., Mer, E., Chang, Y.W. & Black, B.E. Centromeric chromatin clearings demarcate the site of kinetochore formation. Cell 188, 1280–1296 e19 (2025).

78. Carroll, C.W., Silva, M.C., Godek, K.M., Jansen, L.E. & Straight, A.F. Centromere assembly requires the direct recognition of CENP-A nucleosomes by CENP-N. Nat Cell Biol 11, 896–902 (2009).

79. Kato, H. et al. A conserved mechanism for centromeric nucleosome recognition by centromere protein CENP-C. Science 340, 1110–3 (2013).

80. Umbreit, N.T. et al. Kinetochores require oligomerization of Dam1 complex to maintain microtubule attachments against tension and promote biorientation. Nat Commun 5, 4951 (2014).

81. Welburn, J.P. et al. The human kinetochore Ska1 complex facilitates microtubule depolymerization-coupled motility. Dev Cell 16, 374–85 (2009).

82. Gaitanos, T.N. et al. Stable kinetochore-microtubule interactions depend on the Ska complex and its new component Ska3/C13Orf3. EMBO J 28, 1442–52 (2009).

83. Kern, D.M., Monda, J.K., Su, K.C., Wilson-Kubalek, E.M. & Cheeseman, I.M. Astrin-SKAP complex reconstitution reveals its kinetochore interaction with microtubule-bound Ndc80. Elife 6(2017).

84. Sissoko, G.B., Tarasovetc, E.V., Marescal, O., Grishchuk, E.L. & Cheeseman, I.M. Higher-order protein assembly controls kinetochore formation. Nat Cell Biol 26, 45–56 (2024).

85. Kuhn, J. & Dumont, S. Mammalian kinetochores count attached microtubules in a sensitive and switch-like manner. J Cell Biol 218, 3583–3596 (2019).

86. Soares-de-Oliveira, J. et al. Low kinetochore-microtubule occupancy leaves a mitotic memory by delaying checkpoint silencing. Nat Commun 17(2026).

87. Cho, N.H. et al. OpenCell: Endogenous tagging for the cartography of human cellular organization. Science 375, eabi6983 (2022).

88. LaCava, J., Jiang, H. & Rout, M.P. Protein complex affinity capture from cryomilled mammalian cells. J Vis Exp (2016).

89. Wilm, M. et al. Femtomole sequencing of proteins from polyacrylamide gels by nano-electrospray mass spectrometry. Nature 379, 466–9 (1996).

90. Meng, E.C. et al. UCSF ChimeraX: Tools for structure building and analysis. Protein Sci 32, e4792 (2023).

